# Synaptic neuromodulation permits accurate low-dimensional control over neural dynamics that is unattainable by somatic modulation

**DOI:** 10.64898/2026.12.23.776497

**Authors:** Ivan Bulygin, Nicoleta Condruz, James C. Ferguson, Tim P. Vogels

## Abstract

Rapid adaptation of cortical dynamics to changing environments is a hallmark of cognitive function, often thought to be accomplished through neuromodulation. Here, we compared two possible modes of neuromodulation — somatic, changing neuronal response functions, and synaptic, changing synaptic efficacies — in a simple movement control task. We found that somatic modulation often proved to be too coarse-grained to support complex changes in neural dynamics and multidimensional readouts. By contrast, synaptic modulation succeeded by relying on sparse and low-dimensional control distributed across many weakly modulated synapses. To compare the two modes of modulation fairly, we framed them as external neuromodulatory signals that act heterogeneously on many neurons (somatic) or synapses (synaptic) at once. We showed that under simple constraints, somatic modulation was severely limited, whereas synaptic modulation could accurately reshape network dynamics across many distinct movements. Overall, our results establish synaptic modulation as a powerful mechanism for flexible, goal-directed control of cortical dynamics.

## I. Introduction

Animals routinely adapt their behavior to environmental demands, for example, by adjusting the speed or shape of their movements. At the neural level, such adaptations are thought to rely on reshaping the dynamics of the neural networks that give rise to behavior^1–5^. Many studies have provided mechanistic explanations of such flexible network dynamics, for example, through preparatory activity^6–9^, contextual input^10–15^, or feedback^16–21^. Neuromodulation provides a complementary and biologically pervasive mechanism for reshaping circuit dynamics^22–28^, by altering intrinsic neuronal properties (somatic modulation)^29–34^ and/or synaptic efficacies (synaptic modulation)^35–40^.

Somatic modulation has been shown to be an effective adaptation mechanism in many scenarios^41–44^. However, the dimensionality of somatic modulation is limited by the number of neurons and is bound to affect all outgoing synapses of a neuron equally. As such, for certain tasks, somatic modulation may be too coarse-grained to facilitate flexibility of neural dynamics^45,46^. Synaptic modulation offers more fine-grained control by effectively rescaling individual synaptic weights on the fly^47–55^, but this expressiveness may come at the cost of a larger number of control parameters.

Here, we investigated how well somatic and synaptic modulation can mold recurrent network dynamics to adapt their output to novel movements^56^, and how to compare their performance fairly. We show that for more difficult adaptation tasks, synaptic modulation increasingly outperforms somatic modulation, but without a proportional increase in cost. Specifically, synaptic modulation was sparser and lower-dimensional than somatic modulation, i.e., it relied on a smaller proportion of control targets and could be reconstructed from fewer latent modulatory signals. Still, the number of independently modulated synapses far exceeded the number of neurons. We then introduced a constrained model of modulation, in which four distinct modulation channels with monotonic activity profiles acted on either excitatory or inhibitory neurons or synapses. Such modulation sufficed to reshape network dynamics across multiple movements through synaptic but not somatic modulation. Overall, our results establish synaptic modulation as a powerful mechanism for flexible, goal-directed control of recurrent neural dynamics, facilitated by a few monotonic signals acting through fixed, high-dimensional patterns of synaptic susceptibilities.

## II. Results

### Synaptic and somatic modulation of neural dynamics

Neuromodulation provides a powerful means to control neural dynamics by way of either synaptic modulation, i.e., changing individual synapses in a fine-grained intervention (Fig.1Ai), or somatic modulation, by changing the integrative properties of the neuronal response function, and thus its slope (Fig.1Bi). We wanted to understand how these modes of modulation differ in their ability to adapt neural dynamics of an otherwise fixed network to a new task, and whether and when synaptic modulation would be more efficient than somatic. Towards this end, we started our investigation with stability optimized circuits (SOC)^57^, i.e., nonlinear, strongly recurrent inhibition-stabilized networks with sparse Dalean^58^ connectivity *W* whose collective neural dynamics ***x***(*t*) ∈ ℝ^*N*^ evolve according to Eq. 1, where *f* (***x***) is an activation function mapping neural activity into firing rates relative to the baseline (Methods), and *τ* is the time constant. Such SOCs routinely produce transient cortical-like dynamics that return to baseline^59^.

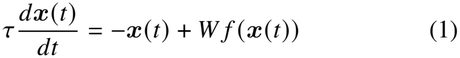

Drawing inspiration from synaptic gating^60^, we introduced synaptic gain modulation as an element-wise product between the original connectivity matrix *W* and a synaptic gain matrix *M*, so that the weight of each synapse *W*_*i j*_ is multiplied by *M*_*i j*_ (Fig.1Ai). Our model of somatic modulation^56^ relies on somatic gains ***g***_*i*_, controlling the slope of the activation function *f* of each neuron *i* (Fig.1Bi). For the synaptic and somatic modulation, gains can be represented as vectors ***M*** and ***g***, with the corresponding lengths *N*_syn_ (number of synapses) and *N* (number of neurons).

To keep modulation gains ***M*** and ***g*** non-negative, thereby preserving the Dalean structure of the network, we obtained them from unconstrained parameters via a nonlinear function *h* (Methods), which maps unconstrained parameters to the non-negative gains^56^, either down-scaling (below one) or up-scaling (above one). Modulation gains of one have no effect, while gains farther from one may have a greater impact on dynamics. To quantify the amount of up- and down-scaling exerted on the network, we introduced modulation strength (Methods). To compare modulation strengths fairly between the two modes, we translated somatic modulation gains into corresponding synaptic gains, given that modulating each neuron corresponds to equally modulating all its outgoing synapses (Fig.1Bi, Methods). At equal modulation strength, random synaptic modulation produced larger changes in network dynamics than random somatic modulation (Fig.1A-Bii), an asymmetry that held across all tested networks (Fig.S1).

**Fig. 1.**
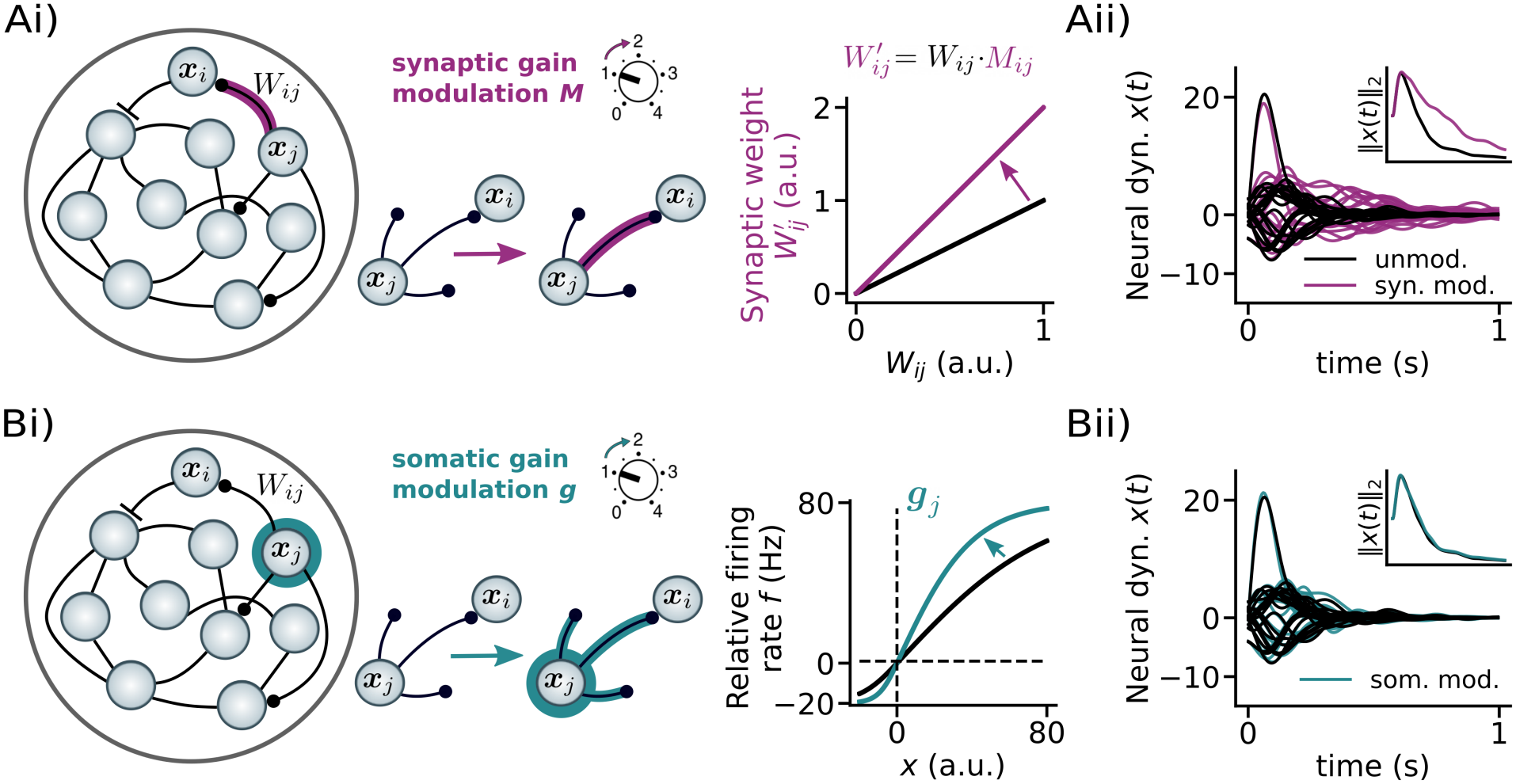
Synaptic *M* and somatic *g* modes of modulation in a recurrent neural network. **A,i:** Synaptic gain modulation (purple) changes the weight magnitude of a synapse by an element-wise multiplication. The modulation pattern ***M*** is defined per synapse. **B,i:** Somatic gain modulation (teal) affects the neuronal response function *f* by changing its slope at the baseline. The modulation pattern ***g*** is defined per neuron. **A-B,ii:** Example traces of neural dynamics ***x***(*t*) before (black) and after random synaptic (purple) or somatic (teal) modulation. Somatic and synaptic gains are random and of equal strength (Methods). The inset shows the magnitude of neural dynamics ∥***x***(*t*) ∥_2_.

### Synaptic modulation outperforms somatic on a reach adaptation task

Next, we wanted to compare synaptic and somatic modes of modulation in their ability to mold network dynamics in a goal-directed manner. Towards this end, we considered a reach adaptation task (Methods), in which a recurrent neural network served as a reservoir to generate transient neural dynamics ***x***(*t*), translated through a linear readout into muscle activity of a reaching movement^56,57,59^. In the absence of modulation, network readout activity produced an initial reach ***y*** (*t*; *γ* = 0) (Fig.2A). The goal of the adaptation was to change network dynamics with appropriate modulation gains, such that the readout activity recapitulates a novel target reach ***y*** (*t*; *γ*), while keeping the network stable (Methods). To test the ability of modulation to perform an increasingly difficult reach adaptation, we varied the target ***y*** (*t*; *γ*) from initial short and simple reaches ***y*** (*t*; *γ*= 0) to longer and more elaborate reaches ***y*** (*t*; *γ* = *N*_*γ*_), where *γ* reflected the degree of variation (Fig.2B, Fig.S2). As *γ* increased and the target deviated from the original movement, the task of reach adaptation became progressively more difficult. Target variation is not the only source of task difficulty, as complex muscle activity often requires high-dimensional control from the motor cortex^4^. To reflect this in our task, we varied the number of readout units *m* that the network controls (Fig.S2). Larger *m* increased the difficulty of the adaptation task by requiring modulation to support adaptation along several dimensions simultaneously.

**Fig. 2.**
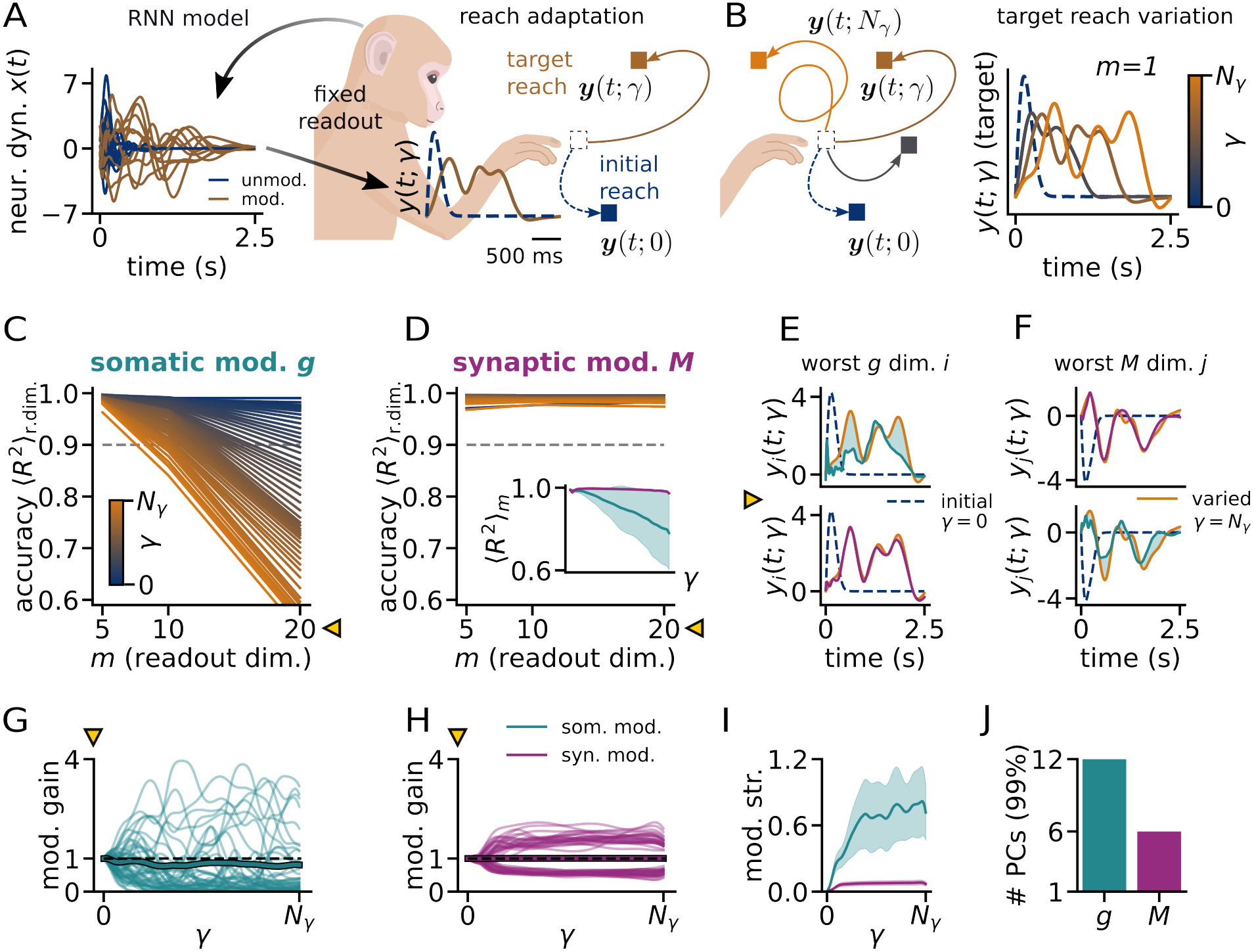
Comparing synaptic and somatic modulation modes on a reach adaptation task. **A:** Illustration of a single reach adaptation task: starting from an initial condition ***x***_0_, an unmodulated RNN produces transient dynamics ***x*** (*t*) (blue, left panel) driving an initial reaching movement ***y*** (*t*; *γ* = 0) (blue dashed, right panel) through a fixed linear readout (Methods). A novel target reach ***y*** (*t*; *γ*) (brown, right) can be achieved by changing neural dynamics (brown, left) via somatic or synaptic modulation. **B:** Gradual variation of both shape and speed of a target reach is controlled by the variable 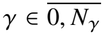 (Methods). Increasing *γ* produced a range of target reaches with increasing length and complexity. *m* is the number of readout dimensions. **C-D:** Adaptation accuracy *R*^2^ (averaged over readout dimensions) for somatic (**C**, teal) and synaptic (**D**, purple) modulation of a network with size *N* = 100, reported for each degree of variation *γ* (indicated by changing hue, see colorbar), across different readout dimensions *m*. The inset shows accuracy (avg. over *m*) as a function of *γ*. Shading indicates one standard deviation (s.d.). **E-F:** Top: examples of the two readout dimensions (*i* and *j*) out of *m* = 20 (yellow triangle) with the highest error of adaptation from the initial reach (blue, dashed) to the target reach with *γ* = *N*_*γ*_ (orange), shown for somatic (**E**) or synaptic (**F**) modulation respectively. Bottom: adaptation along the same readout dimension as on top, provided by the other mode of modulation (synaptic in **E**; somatic in **F**). Shading indicates the error. **G-H:** Example traces of the modulation gains across target variation *γ*. The average gain is shown in bold. **I:** Strength of the modulation gains, reported across *γ*. Shading indicates 1/3 s.d. **J:** Number of principal components (PCs) explaining 99% of the modulation gains variance across *γ*.

Mirroring the smooth variation of the adaptation target with *γ*, the synaptic and somatic modulation gains (***M*** (*γ*) and ***g*** (*γ*)) were also constrained to vary smoothly with *γ*. Each neuron or synapse was controlled by an independent continuous modulation signal over *γ* with a fixed number of tunable parameters (Methods). In total, synaptic modulation had *N*_syn_ / *N* times more parameters than somatic modulation. We then optimized ***M*** (*γ*) or ***g*** (*γ*) to minimize the error between the network readout and target ***y*** (*t*; *γ*) across different *γ*, while keeping the network stable (Methods). After optimization, we observed that the average adaptation accuracy *R*^2^ attained by somatic modulation decreased monotonically with increasing readout dimensionality *m* and variation degree *γ* (Fig.2C). For *m* ≥ 10 and large *γ*, somatic adaptation accuracy fell below the threshold value 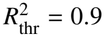, which we used to define a borderline accurate adaptation. Synaptic modulation, by contrast, remained above the threshold for all *γ* and *m* (Fig.2D).

For the most difficult adaptation task (*γ* = *N*_*γ*_, *m* = 20), we identified, separately for each modulation mode, the “worst” of *m* readout dimensions – with the largest adaptation error, i.e., the difference between the adapted readout and the target over time (Fig.2E-F, top; shading indicates the error). We then examined how well the other modulation mode adapted the same readout of the same network (Fig.2E-F, bottom). Synaptic mode accurately adapted the “worst” dimension for somatic modulation (Fig.2E, bottom), whereas the reverse did not hold (Fig.2F, bottom).

When comparing modulation gains ***M*** (*γ*) and ***g*** (*γ*) after optimization, we observed a qualitative difference – somatic gains displayed large fluctuations across *γ* in frequency and magnitude (Fig.2G), while synaptic modulation had overall smaller magnitude and changed more smoothly with *γ* (Fig.2H). We used two metrics to quantify these differences: modulation strength, reflecting the average magnitude of up- or down-scaling gains, and modulation dimensionality, capturing the complexity of the high-dimensional modulation signal across

*γ* using principal component analysis (Methods). We observed that modulation strength increased with *γ* for both modes, but for synaptic it saturated at a low value, whereas for somatic it continued to increase (Fig.2I). Furthermore, somatic modulation had to rely on higher-dimensional modulatory control that varied more strongly across *γ* than synaptic modulation (Fig.2J).

### Synaptic modulation adapts more accurately at lower cost

Next, we asked how adaptation accuracy and its associated costs (modulation strength and modulation dimensionality) depended on network size *N* and task dimensionality *m*. We observed that across all *N* and *m*, synaptic modulation consistently matched or exceeded the accuracy of somatic modulation, with the gap widening as *m* increased or *N* decreased (Fig.3A). To understand how somatic and synaptic modulation perform at the level of individual variations *γ* of a reaching movement, we zoomed in on the results with *m* = 20 readout dimensions (Fig.3B-C). We observed that somatic modulation gradually failed to provide accurate adaptation as the degree of the reach variation *γ* increased, and that this drop in accuracy became more pronounced in smaller networks. Meanwhile, synaptic modulation showed almost no such decrease in accuracy with *γ* for all network sizes *N* (Fig.3B). A similar drop in accuracy was observed for somatic modulation across twenty individual readout dimensions (Fig.3C), leaving some of them adapted better than others, while synaptic modulation provided equally accurate adaptation across all dimensions.

**Fig. 3.**
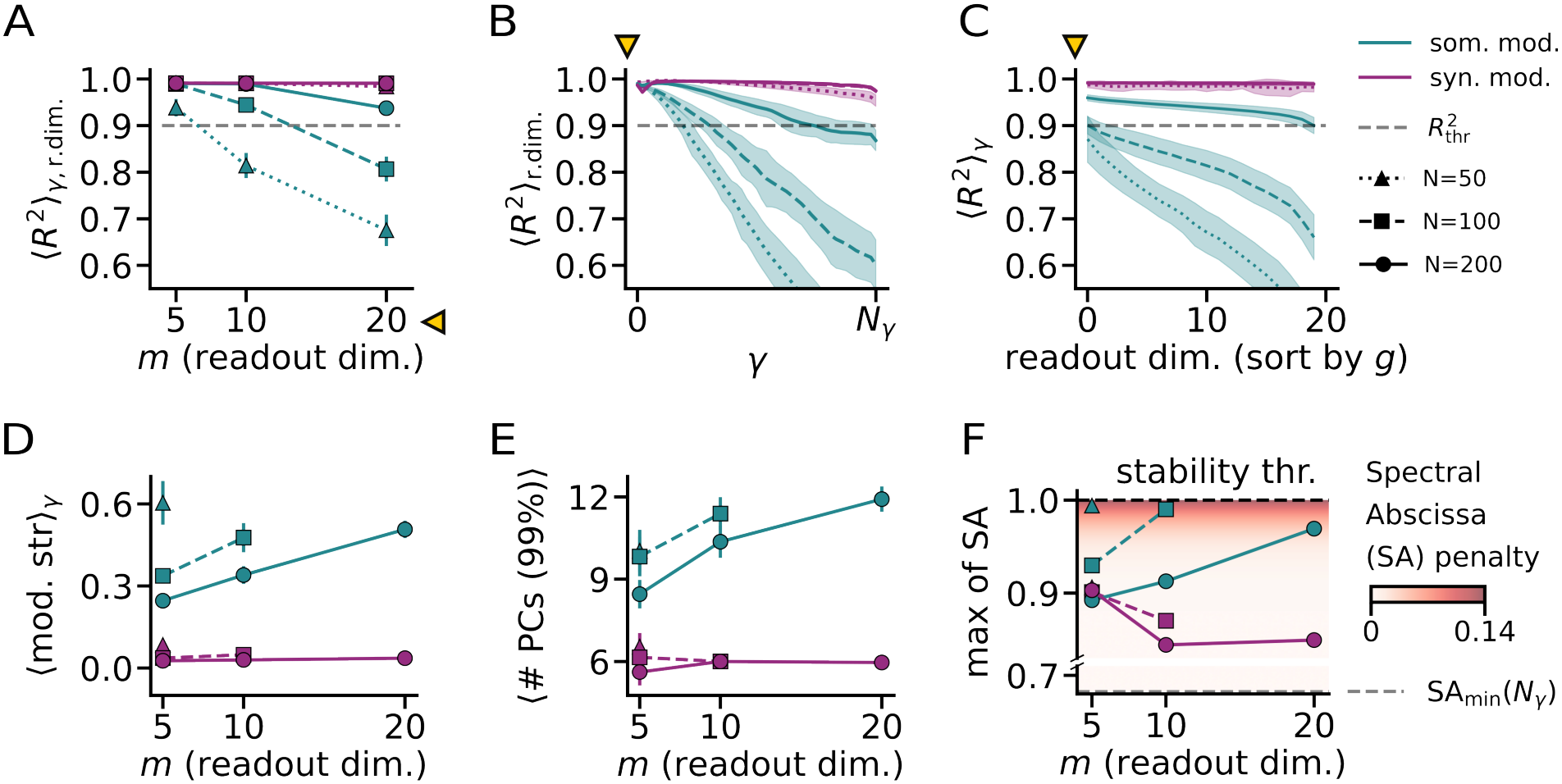
Comparing modulation modes across network sizes *N* and task dimensionalities *m*. **A:** Adaptation accuracy (avg. over variation degree *γ* and individual readout dimensions) for somatic (teal) and synaptic modulation (purple), reported for different network sizes *N* (see legend), as a function of the number of readout dimensions *m*. Error bars indicate one s.d. **B:** Adaptation accuracy (avg. over readout dim.) for *m* = 20 (yellow triangle), as a function of variation degree *γ*. **C:** Adaptation accuracy (avg. over *γ*) as a function of individual readout dimensions for *m* = 20. Readout dimensions are sorted in decreasing order based on the accuracy attained by somatic modulation. **D:** Modulation strength (avg. over *γ*) reported across *m*. **E:** Number of principal components (PCs) explaining 99% of the modulation gains variance over *γ*, reported across *m*. **F:** Spectral abscissa (SA) of the modulated network connectivity, an indicator of the stability of the linearized dynamics (Methods), as a function of *m*. Markers show the largest SA attained by modulation for a given *N*, over all networks, reaches, trials and *γ*. Black dashed line: SA = 1, above which the network is unstable. Red shading: magnitude of the SA penalty that keeps the modulated network stable during optimization (Methods). Grey dashed line: minimal SA SA_min_ at *γ* = *N*_*γ*_ across all adaptation results with accuracy above 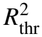 (Methods), indicating minimal eigenspectrum shift towards slow modes that is sufficient for adaptation. Panels **D-F** show only combinations of *N* and *m* where average accuracy for *both* modulation modes surpassed the threshold 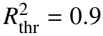 with a margin (Methods).

We also wanted to understand whether successful adaptation to a difficult task (large *m*) would incur a cost of increased strength and dimensionality of modulation gains. To this end, we selected only those combinations of network size *N* and task dimensionality *m* for which *both* modulation modes exceeded, on average, the adaptation accuracy threshold 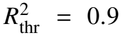 (Methods). Across all selected combinations, successful adaptation by somatic modulation required greater strength and higher dimensionality of the gains than by synaptic modulation (Fig.3D-E). This difference was most pronounced for smaller networks and more difficult tasks: under somatic modulation, both strength and dimensionality of the modulation gains increased markedly as *N* decreased or *m* grew.

To adapt readouts to large target variations *γ*, corresponding to long target reaches, both modulation modes introduced slow dynamical modes, by moving some eigenvalues of the modulated connectivity *W*_mod_ closer to the stability threshold (Fig.3F). This shift was measured with the spectral abscissa (SA) of *W*_mod_, taking its largest value across *γ* and runs. We observed that, despite the active penalty on increasing SA (Methods), somatic mode brought networks closer to the stability threshold than synaptic, suggesting that adaptation by somatic gains is more constrained by stability requirements.

### Synaptic modulation relies on a smaller fraction of synapses than somatic

One possible explanation for the superior performance of synaptic modulation may lie in the sheer number of tunable parameters. Synapses offer substantially more degrees of freedom than neurons, and by utilizing all of them (modulating each synapse independently), synaptic modulation can explore a larger space of modulated connectivity matrices than somatic. On the other hand, high dimensionality often comes with high redundancy, and not all synapses may need to be modulated, especially if the network is sufficiently big or the adaptation task is sufficiently simple. We thus wondered whether all synapses (or neurons) had to be modulated, or whether some of them were redundant, i.e., could be excluded from modulation without loss of adaptation accuracy.

To answer this question, we gradually removed modulatory gain controls, starting with the weakest ones, noting when adaptation accuracy was noticeably impaired (Methods). As in the previous section, we first selected only those results (combinations of *N* and *m*) where both modes of modulation achieved average adaptation performance above the threshold 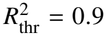. We started by excluding *p*% of the weakest modulation gains (Fig.4A), arriving at a coarser version of the original neuromodulatory pattern. For both modes, as *p* increased and only strong modulation gains remained, accuracy decayed gradually (Fig.4B). Then we defined *p*\* as the maximum percentage of gains that could be excluded across all degrees of variation *γ*, without significant loss in adaptation accuracy (Methods). Accuracy decayed much more slowly with synaptic than with somatic modulation, thereby allowing the exclusion of a larger *p*\*% of synaptic gains than of somatic. We then compared the average percentage of excluded synaptic controls across reach variations *γ* for both modes of modulation (excluding a neuronal gain was equivalent to excluding gains on all corresponding synapses that the neuron projects to; see Methods). Naturally, for *γ* = 0 (the target reach is equal to the initial, learned reach), no adaptation was required, and all synaptic gains could be excluded (Fig.4C). Yet, as deviation from the initial target increased with *γ*, adaptation demands increased as well, and fewer synaptic gains could be excluded without a significant loss of accuracy. Nevertheless, across all *γ*, the fraction of redundant synaptic gains was consistently higher for synaptic modulation. The strength of the remaining modulation gains increased gradually with *γ*, remaining substantially lower for synaptic modulation than for somatic (Fig.4D), which reaffirmed our previous results (Fig.3D). Both observations (Fig.4C-D) were consistent across different network sizes *N*, with smaller networks requiring denser and stronger modulation for adaptation. Our results demonstrated that many individual gains were redundant across different *γ* — more so for synaptic modulation. We thus wondered whether neurons or synapses could be excluded from modulation entirely, i.e., for all *γ* (Fig.4E). To assess this, we removed the *q*% of neurons (or synapses) that had been most heavily sparsified in the previous step (reflected by large *p*_column_, Fig.4A). As before, adaptation accuracy decayed for both modes with increasing *q* (Fig.4F), but for somatic modulation it collapsed as soon as the first few neurons were removed, whereas under synaptic modulation it declined gradually, showing that a larger fraction *q*\* of synapses than of neurons could be safely excluded. Since excluding each neuron corresponds to excluding all its efferent synapses, we compared the average fraction of excluded synapses for both modes (Fig.4G). For both modes, the fraction of excluded synapses decreased with *m*, as adaptation demands grew, and increased with network size *N*. Synaptic modulation could exclude up to a quarter of all synapses on average, whereas somatic modulation excluded at most about one percent, both in the easiest condition (*N* = 200, *m* = 5). Even so, synaptic modulation still controlled up to forty times more independent targets (synapses) than somatic modulation (neurons), and thus exerted finer-grained control over the network (Fig.4H).

**Fig. 4.**
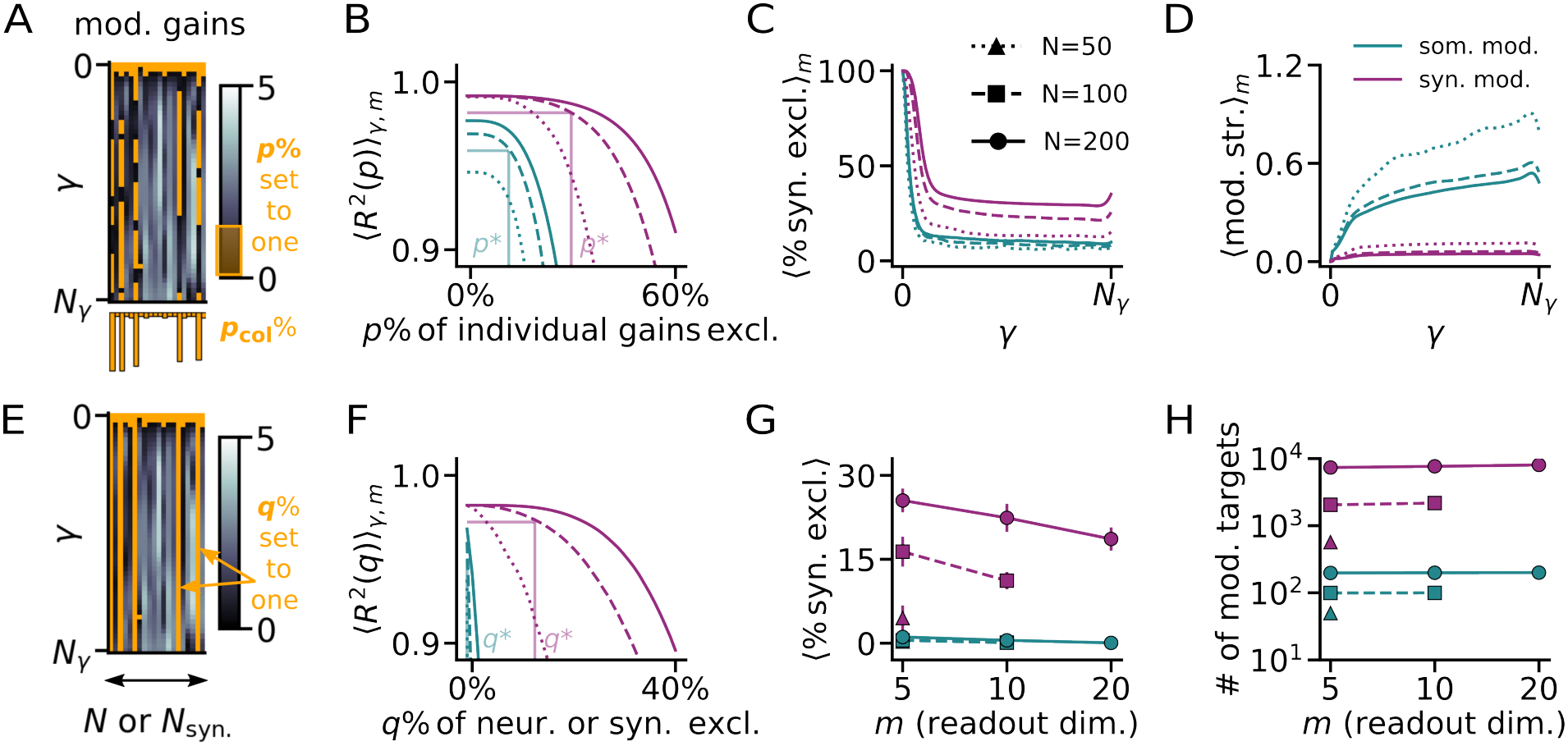
Excluding neurons or synapses from modulation without loss of accuracy. **A:** Illustration of the *first* sparsification step. Optimized modulation gains across all target variations *γ* are stacked row-wise: each row represents ***g*** (*γ*) with length *N* for somatic modulation or ***M*** (*γ*) with length *N*_syn_ for synaptic. We exclude *p*% of the gains with the smallest strength (colorbar) by setting them to one, which corresponds to the absence of modulation. The inset below the x-axis shows fraction *p*_column_ of excluded gains across *γ* for each neuron or synapse, without a significant loss in accuracy (for *p*\*, see panel B). **B:** Adaptation accuracy (avg. over *γ* and different task dimensions *m*), after excluding *p*% of the weakest gains. The value *p*\* is the maximal percentage of gains excluded, without a significant loss in accuracy (Methods). **C:** Average percentage of synapses excluded with *p*\*, as a function of *γ*. For strength and sparsity comparisons, somatic gains are translated into equivalent synaptic ones (excluding a single neuron corresponds to excluding all of its outgoing synapses, see Methods). **D:** Average strength of the remaining modulation gains, after sparsification with *p*\*, as a function of *γ*. **E:** Illustration of the *second* sparsification step. Neurons or synapses are excluded from modulation for all *γ* in order of their *p*_column_ – a fraction of excluded gains across different *γ* in the first step. **F:** Adaptation accuracy (avg. over *γ* and *m*), after excluding *q*% of neurons or synapses with largest *p*_column_. The value *q*\* denotes the maximal percentage of neurons or synapses excluded, without significant loss in accuracy. **G:** Average percentage of the synapses excluded with *q*\*, across different numbers of readout dimensions *m*. **H:** Average number of independently modulated targets (neurons for somatic, synapses for synaptic modulation) remaining after both sparsification steps, across *m*. All results correspond to the combinations of *N* and *m*, where average accuracy for *both* modulation modes surpassed 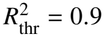 with a margin (Methods).

A fair comparison of the two modes thus requires that the network receive the same number of independent modulatory signals, whether they target neurons or synapses. The most direct way to achieve this is to restrict synaptic modulation to only *N* synapses. However, as shown above, synapses differ in how useful they are for modulation. Because searching over all possible sets of *N* synapses is computationally infeasible, we ranked synapses by how much their modulation contributed to the change in connectivity (Methods).

We then selected the *N* highest-ranked (top) synapses and, for comparison, the *N* lowest-ranked (bottom) ones (Fig.S5), and re-optimized synaptic modulation now restricted to each set of synapses. Modulating only the top-*N* synapses 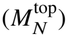 still achieved adaptation close to the chosen threshold 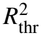 (Fig.S6A), though not as accurate as somatic modulation. In contrast, modulating the bottom-*N* synapses 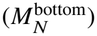 failed altogether. Comprising mostly weak inhibitory weights, the 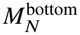 set could not raise the SA as adaptation requires (Fig.3F), failing to introduce slow modes into the dynamics (Fig.S6B, Fig.S5C,D). The poorer performance of restricted synaptic modulation was nevertheless expected, since a single neuronal gain affects all outgoing synapses of a neuron at once, thereby affecting the dynamics more than the modulation of a single synapse could (Fig.S4B,D).

As restricted synaptic modulation required a careful choice of synapses, and somatic modulation was often too coarse for the most difficult tasks (*m* = 20), we asked whether the two modes could complement each other when optimized together. Such joint modulation 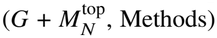 was consistently more accurate than somatic modulation alone (Fig.S7A). It was also more accurate than synaptic modulation of the top 2*N* synapses 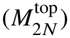, although the difference became negligible for *N* = 200. Removing the synaptic part made the joint solution inaccurate and destabilized about a third of the networks, whereas removing the somatic part destabilized almost all of them (Fig.S7B). Taken together, these results suggest that synaptic modulation works well when it can act on many synapses (more than *N*) that are well-suited for modulation, for example because their weights are strong (Fig.S4A,C). Next, we investigate whether each of these synapses needs its own independent modulatory signal, or whether a few signals shared across many synapses would suffice.

### SVD reveals latent structure of the modulation gains

Up to this point, every neuron or synapse that remained after sparsification was driven by its own independent modulatory signal across *γ*, so synaptic mode still had far more tunable parameters than somatic. Meanwhile, experimental evidence suggests that neuronal networks are typically influenced by a limited set of neuromodulatory systems^24,61,62^, although the susceptibility to a given neuromodulator varies substantially across neurons and synapses^63–69^. Translated into our framework, each neuromodulator has its own activity profile *l*_*i*_ (*γ*) across task variation *γ*, and its own fixed pattern of neuronal or synaptic susceptibilities *T*_*i*_, specifying how strongly each neuron or synapse is affected by (susceptible to) a neuromodulator. When several neuromodulators converge on the same neuron or synapse, we model their cumulative effect as a linear summation. To respect the Dalean structure of the network under modulation, we apply the same nonlinear function *h* that maps unconstrained parameters to non-negative gains (Methods). Together, the cumulative effect of *k* neuromodulators is captured as:

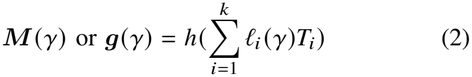

In this formulation, modulatory control is shifted from individual synapses or neurons to a small number of global neuromodulators. We then asked whether optimized modulation gains ***M*** (*γ*) or ***g*** (*γ*), despite being defined per neuron or per synapse, could be represented as the combined action of multiple latent neuromodulators with activities *l*_*i*_ (*γ*) and susceptibility patterns *T*_*i*_. To recover such latent neuromodulators, we applied singular value decomposition (SVD) to the optimized (and then sparsified) modulation parameters (from which modulation gains were obtained by applying *h*).

Specifically, for all *γ* we stacked row-wise vectors ***θ*** *(γ*) of sparsified modulation parameters (of size *N*^spars.^ for somatic and 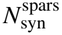. for synaptic), obtaining a sparsified matrix of modulation parameters (of shape 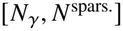, for somatic and 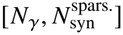 for synaptic, Methods). Using SVD, we then decomposed each matrix of modulation parameters (referred to as original) into a product of three matrices: *U*, Σ, and *V*^⊤^ (Fig.5A). We interpreted each *i*-th column, *U*_*i*_ of *U*, as normalized activity of a latent neuromodulator *l*_*i*_ (*γ*)/*σ*_*i*_ across task variations *γ* (rows of *U*). Each row 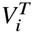 of *V*^⊤^ then corresponded to the susceptibility pattern *T*_*i*_ across neurons or synapses. Together, these components express modulation parameters as a sum of contributions from individual latent neuromodulators (Eq. 3). The non-negative singular values *σ*_*i*_ (in decreasing order) reflect the magnitudes of the activities *l*_*i*_ (*γ*), and therefore the contribution of each neuromodulator to this sum, such that:

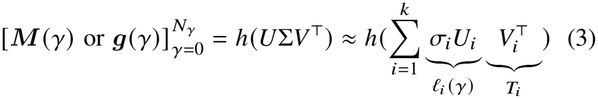

**Fig. 5.**
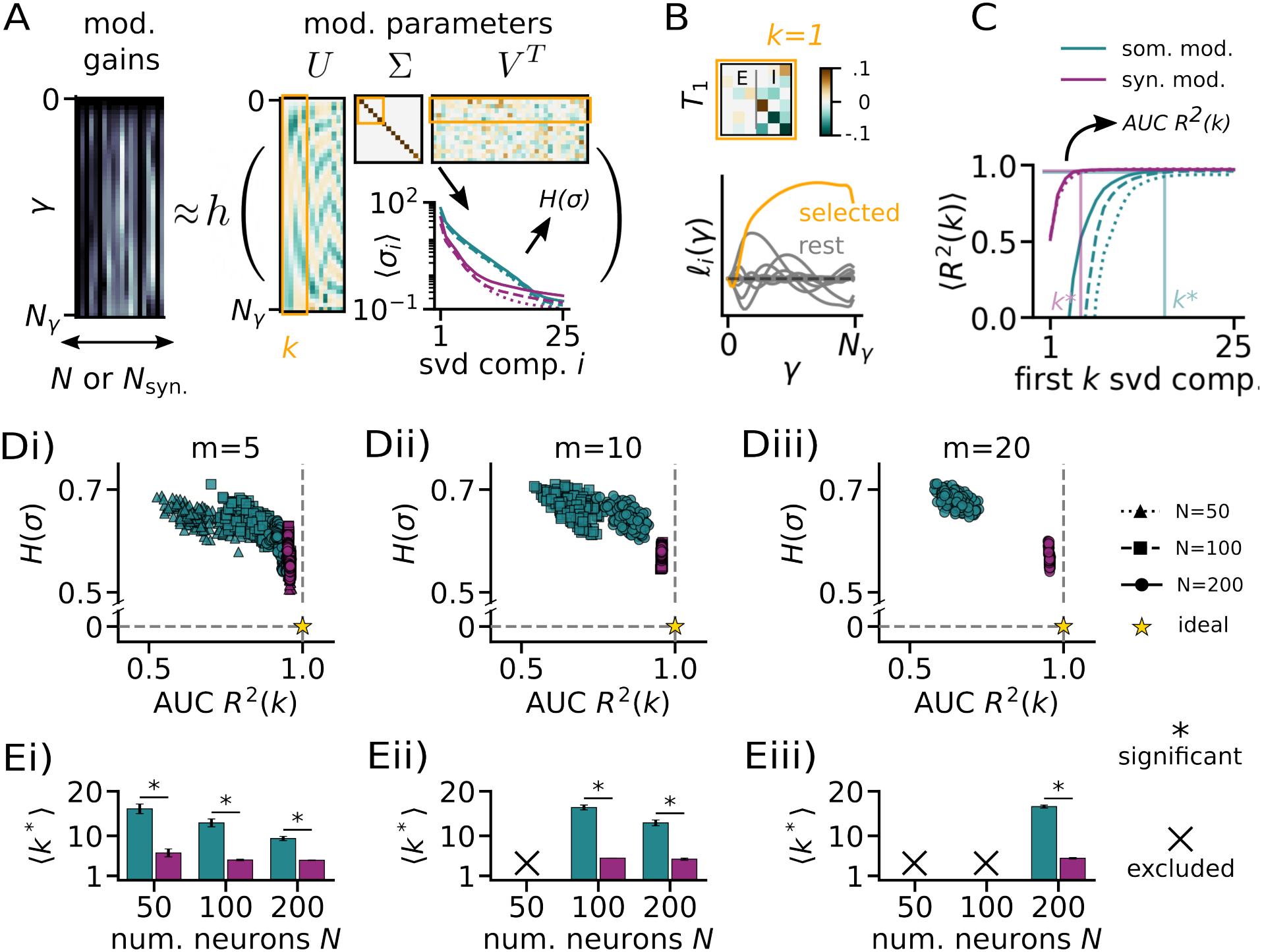
SVD reveals latent structure of the modulation gains. **A:** Illustration of the singular value decomposition (SVD) applied to the learned modulation parameters. Modulation gains are obtained from modulation parameters through the function *h* (Methods). The *k*-rank approximation of the modulation parameters matrix is obtained by keeping the first *k* largest singular values *σ* (orange) and setting the rest to zero. Singular values *σ* (avg. over different *m*) across different network sizes *N* are shown in the inset. Entropy of normalized singular values *H* (*σ*) quantifies the steepness of the decay of *σ*. **B:** Illustration of the first SVD component (*i* = 1) of synaptic modulation ***M****(γ*). *top:* susceptibility pattern 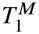 across excitatory (E) and inhibitory (I) synapses shows heterogeneous up- (brown) and down-scaling (green) effects of the selected neuromodulator within each population. *bottom:* activity profile *l*_1_(*γ*) = *σ*_1_*U*_1_(*γ*) (orange) of the selected neuromodulator *i* = 1, compared to the remaining components *i* > 1 (gray). **C:** Average adaptation accuracy for a *k*-rank approximation of the learned gains. *k*^*^ corresponds to the minimal number of low-rank components *k* sufficient to closely recapitulate adaptation accuracy of the original modulation gains (Methods). Area under *R*^2^ (*k*) curve (AUC) quantifies how fast *R*^2^ (*k*) grows with *k* (Methods). **D,i-iii:** Entropy *H* (*σ*) of the singular values and area under the *R*^2^(*k*) curve (AUC) for different numbers of readout units *m*, reflecting task difficulty. Every point corresponds to a single optimization result. The star (yellow) indicates metrics values corresponding to perfect adaptation accuracy achieved with a single latent neuromodulator (*k* = 1). **E,i-iii:** Average values ⟨*k*^*^⟩ are reported for different network sizes *N*. Bars show the mean and error bars one s.d. across the networks. Horizontal lines indicate paired comparisons across networks (Methods). All results correspond to the combinations of *N* and *m*, where average accuracy for *both* modulation modes surpassed 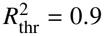 with a margin (Methods).

By retaining only the first *k* singular values while setting the rest to zero, we obtained a *k*-rank approximation of the modulation parameters matrix, thereby reducing the original modulation gains across *γ* to a joint action of *k* latent neuromodulators, constructed from the first *k* columns of *U* and first *k* rows of *V*^⊤^ (Fig.5A, orange). We limited our initial analysis to *k*_max_ = 25, a sufficient number of components to allow a close approximation of the original matrix of modulation gains (Methods).

The steepness of the decay of the singular values 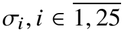 provides a qualitative read-out of how many components are needed to approximate the original matrix^70^. To describe the decay shape with a single number, we used the entropy of the normalized singular values^71^, where lower entropy *H* (*σ*) corresponds to steeper decay and thus to a lower-rank modulation — one that can be reconstructed from the combined action of fewer latent neuromodulators. By retaining only the first component (*k* = 1) associated with the largest singular value *σ*_1_, we illustrated the profile of a neuromodulator that contributes the most to synaptic modulation (Fig.5B). We observed that neuromodulator activity *l*_1_ (*γ*) = *σ*_1_*U*_1_ (*γ*) (Fig.5B, bottom, orange) of the selected component (*i* = 1) had a larger amplitude and a stronger correlation with task variation degree *γ* (not shown) than activities of the remaining components, associated with *σ*_*i*>1_ (gray). Susceptibilities 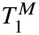 were dispersed heterogeneously across different synapses: excitatory or inhibitory synapses could be up- (brown) or down-scaled (green) by the same neuromodulator (Fig.5B, top).

Neither the singular-value entropy *H* (*σ*) nor the neuromodulator profiles (*l*_*i*_ and *T*_*i*_) were sufficient to determine whether a chosen low-rank approximation of the original modulation gains was useful in the adaptation task. Therefore, we constructed *k*-rank approximations with progressively increasing *k*, and identified *k*\* – the minimal number of latent neuromodulators sufficient to closely recapitulate adaptation performance of the original modulation gains (Fig.5C). Across all network sizes *N*, adaptation accuracy of reconstructed synaptic modulation saturated faster with *k* than that of somatic, yielding a correspondingly smaller *k*\*. Since the increase of *R*^2^ (*k*) does not have to be monotonic, we used a complementary metric, the area under the *R*^2^ (*k*) curve (AUC), reflecting how quickly adaptation accuracy increases with *k* (Methods). Together, the entropy *H* (*σ*) and the AUC of *R*^2^ (*k*) captured complementary aspects of modulation gains compressibility, where *H* (*σ*) is a *structural* measure of redundancy, while AUC is a *functional* measure of performance.

Across different readout dimensionalities *m* and network sizes *N*, synaptic modulation consistently showed lower entropy and higher AUC (Fig.5Di–iii), placing it closer to the hypothetical ideal regime (yellow star) in which a single neuromodulator (*k* = 1) would suffice to provide perfect adaptation across all *γ*. Furthermore, as adaptation difficulty increased with *m* (Fig.5D,E, from i to iii), we observed a growing separation between synaptic and somatic modulation in the coordinate space of the two metrics, indicating that synaptic modulation could be recapitulated by far fewer neuromodulators than somatic modulation. Looking at *k*\* directly confirmed this: across network sizes and readout dimensionalities, fewer components were sufficient for synaptic modulation to recapitulate accurate adaptation than for somatic (Fig.5Ei–iii), with the gap growing with smaller *N* or larger *m*.

Our results show that synaptic modulation is compressible not only at the level of individual synapses, but also at the collective level of neuromodulation patterns: its full adaptive effect can be reconstructed from only a handful of latent neuromodulators. Thus, from a computational perspective, when the number of neuromodulators is limited, synaptic modulation can provide a better mechanism of control over the network.

### Somatic adaptation through constrained modulation channels is limited

In the previous section, we recovered latent neuromodulators from the optimized modulation gains. The activity profile *l*_*i*_ (*γ*) = *σ*_*i*_*U*_*i*_ of a latent neuromodulator could take negative values and change non-monotonically with *γ*, while its susceptibilities 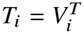 could up-scale some targets and down-scale others within the same population (Fig.5B). Such mixed effects are biologically plausible, as a single neuromodulator commonly acts on neurons or synapses through several co-expressed receptor types, often with opposing effects^64,72,73^. Nevertheless, a component that can arbitrarily up- or down-scale any target, while also changing non-monotonically with *γ*, does not allow for a clear interpretation of its effect on the network.

Here, instead of recovering unconstrained latent components via SVD, we parametrized modulation directly as in Eq. 2, and jointly optimized activity profiles *l*_*i*_ (*γ*) and susceptibilities *T*_*i*_ on the reach adaptation task (Methods). To make the effect of each component *i* interpretable, we constrained it to a single *modulation channel*, acting on a specific target type (excitatory or inhibitory) with a specific direction (up- or down-scaling), which yielded four distinct modulation channels (Fig.6A,B). The activity *l*_*i*_ (*γ*) of each channel was constrained to be non-negative and to increase monotonically with *γ* at a learnable curvature (Fig.6A, Methods), reflecting that neuromodulator release is non-negative and is reported to correlate with vigor, effort and movement length^74–80^. Neurons or synapses of the target type had learnable susceptibilities *T*_*i*_ (shared across *γ*) of a fixed sign, specifying how strongly they responded to the channel (Fig.6B). The final modulation pattern was then constructed as in Eq. 2, with *h* enforcing non-negative gains (Methods).

**Fig. 6.**
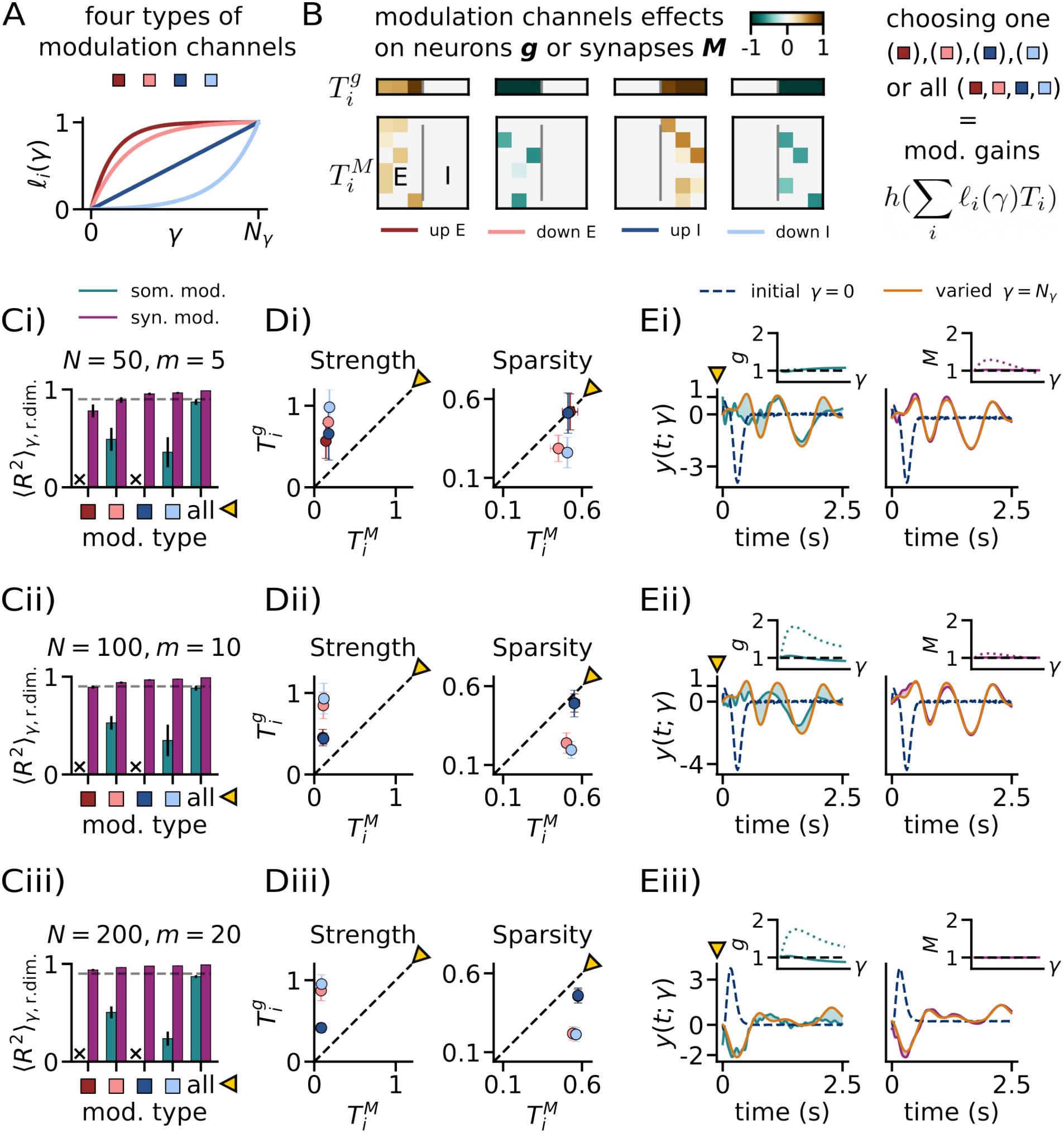
Reach adaptation through different modulation channels. **A-B:** Schematic of the action of constrained modulation channels. **A:** Four independent modulation channels act on the network (colored squares), each with a monotonic activity profile *l*_*i*_ (*γ*) and learnable curvature. Each channel acts on either excitatory (red) or inhibitory (blue) targets and exerts either an up-scaling (dark) or a down-scaling (light) effect. **B:** Each channel has learnable susceptibilities over neurons 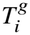 or synapses 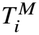 (Methods). The modulation gains ***M*** (*γ*) and ***g*** (*γ*) are obtained by summing the contributions of the chosen channels – either one or all of them – and applying the element-wise function *h* (Methods). Both curvatures and susceptibilities are optimized on the same reach adaptation task. **C,i-iii:** Adaptation accuracy (avg. over *γ* and readout dim.) of networks with a single channel (colored squares) or with all four (*all*), under somatic (teal) and synaptic (purple) modulation; error bars indicate one s.d. Crosses indicate avg. accuracy below zero. The triangle (yellow) indicates that all four channels were used. **D,i-iii:** Strength and sparsity (fraction of unmodulated synapses) of the learned susceptibilities, somatic 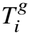 against synaptic 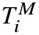; each circle is one channel type (color). **E,i-iii:** Examples of readout adaptation under somatic (left, teal) and synaptic (right, purple) modulation, from the initial reach (blue, dashed) to the target (orange), shown for one readout dimension; shading indicates the error. **Inset:** Example of the most non-monotonic modulation gain (dotted line), and the average modulation gain (solid line) as a function of *γ* ∈ [0, *N*_*γ*_].

A single modulation channel thus provides a more interpretable, but also much more constrained form of modulation than biology offers. However, with all four such channels combined, the modulation gain of each neuron or synapse can switch between up- and down-scaling and change non-monotonically with *γ* (as a combination of the different monotonic activity profiles). This composition of four channels, therefore, is consistent with a single realistic neuromodulator acting through four distinct receptor-defined actions across cell types (excitatory and inhibitory).

To test whether either modulation mode remained effective under these constraints, we optimized each mode on the same reach adaptation task as before. We associated each network size *N* with a readout dimensionality *m* for which both modes of modulation had previously shown above-threshold adaptation in the unconstrained setting (Fig.3), so that the drop in performance could be attributed to the added constraints. We then compared adaptation accuracy when only one of the four modulation channels was active (up- or down-scaling of excitatory or inhibitory targets), or all four together (Fig.6Ci–iii).

Across all three network sizes *N*, at least one type of modulation channel was sufficient for synaptic mode to meet adaptation demands (Fig.6C, purple); modulating inhibitory synapses was more effective for small networks, regardless of whether the channel scaled them up or down (Discussion). Somatic mode, by contrast, fell below the accuracy threshold for every individual channel across all network sizes (Fig.6C, teal), and for the two up-scaling configurations — acting on either excitatory or inhibitory neurons — accuracy remained below zero. A likely mechanistic explanation of such poor performance lies in how somatic up- and down-scaling reshape the spectrum of the modulated connectivity, and thereby the timescales of resulting neural dynamics^81^. Each of the four channel types produced a stereotyped change in the eigenspectrum, with consistent downstream effects on both neural activity and the readout (Fig.S8).

Specifically, regardless of whether excitatory or inhibitory neurons were modulated, somatic up-scaling primarily affected eigenvalues with large imaginary parts, leaving a consistent gap in the modulated eigenspectrum that corresponds to eigenvalues with large real but small imaginary parts (Fig.S8Ai,iii). By doing so, somatic up-scaling failed to introduce slow, long-lasting modes that could elongate neural dynamics in time (Fig.S8Bi,iii), leaving the duration of the readout nearly unchanged (Fig.S8Ci,iii). The task of reach adaptation for large *γ*, however, demanded the opposite: producing long and complex transient dynamics that could be translated into correspondingly long and complex readout trajectories that would match the target. Thus, somatic up-scaling could reshape the dynamics only in the directions the task did not require, which explains its failure regardless of which cell type (excitatory or inhibitory) was targeted. The effect of somatic down-scaling was less clear – despite the necessary modes being seemingly present in the modulated eigenspectrum (Fig.S8Aii,iv), adaptation of the readout to a novel reach remained poor (Fig.S8Cii,iv).

The failures of individual modulation channels (Fig.6C) do not reveal whether somatic modulation is limited by its restriction to a single direction (e.g., up-scaling) or to a single cell type. We found that combining an excitatory and an inhibitory channel (sharing the same activity profile *l* (*γ*)) consistently improved adaptation accuracy over either channel alone (Fig.S9, Methods). Down-scaling of both cell types led to the highest adaptation accuracy across such combinations, while up-scaling both led to the lowest (Fig.S9A), with other combinations in between (Fig.S9B). This suggests that the direction of somatic modulation matters more than the targeted cell type. Using all four channels sharing the same activity profile (Fig.S9C, “all tied”) allowed a neuromodulator to up- or down-scale arbitrary neurons, but significantly improved on down-scaling all neurons only for the smallest network size. Furthermore, it was consistently less accurate than using four channels with independent activity profiles (Fig.S9C, “all”), which let the final modulation gains change non-monotonically with *γ*. Meanwhile, using independent activity profiles for synaptic mode led to only negligible improvement, suggesting that somatic modulation benefits more from non-monotonic gains than synaptic.

With all four independent modulation channels (Fig.6C, yellow triangle), somatic mode came close to the threshold but stayed below it, while synaptic surpassed it. We visualized this difference for *γ* = *N*_*γ*_ (Fig.6E). Notably, the two modes used the four available channels in qualitatively different ways (Fig.6Di–iii). Somatic modulation assigned strong, dense neuronal susceptibilities to down-scaling channels leading in most cases to an average gain below one as the activity of the channels increased with *γ* (Fig.6Eii–iii, inset, teal). Synaptic modulation, on the other hand, assigned overall smaller and sparser synaptic susceptibilities, with their strengths distributed more evenly across all four types of channels, resulting in a balanced modulation, with the average gain close to one (Fig.6Ei–iii, inset, purple).

### Synaptic modulation facilitates adaptations across multiple movements

We showed that no single modulation channel was sufficient for precise, above-threshold somatic adaptation. Despite this limitation, one might still argue that combining all four independent modulation channels enables somatic modulation to provide *good enough* adaptation for novel reaches. The dynamical repertoire of the motor cortex, however, extends well beyond single-arm reaches^59,82,83^, and the same neuromodulatory signal may need to be reused across many movements^75,84,85^. We thus wondered whether a single set of all four modulation channels, with both activity profiles and susceptibilities shared across movements, had the capacity to support adaptation of multiple high-dimensional reaching movements simultaneously.

We modeled *S* movements 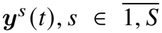 as the readout activity unfolding from corresponding initial conditions 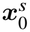, where *s* indicates the identity of the movement (Fig.7A and Fig.S2). The task was, as before, to provide readout adaptation to novel reaches ***y***^*s*^ (*t*; *γ*) by learning constrained susceptibilities *T*_*i*_ and channel activities *l*_*i*_(*γ*), but now sharing them across all *S* movements. We observed that the accuracy of somatic modulation dropped sharply as the number of reaches *S* increased, whereas synaptic modulation maintained accurate adaptation for up to *S* = 15 simultaneous reaches for network size *N* = 200 and *m* = 30 readout dimensions (Fig.7B-C). Since activity profiles and susceptibilities were optimized on all *S* reaches, this result only reflects the capacity of a single set of modulation channels to support several adaptations at once, rather than its generalization to novel reaches.

**Fig. 7.**
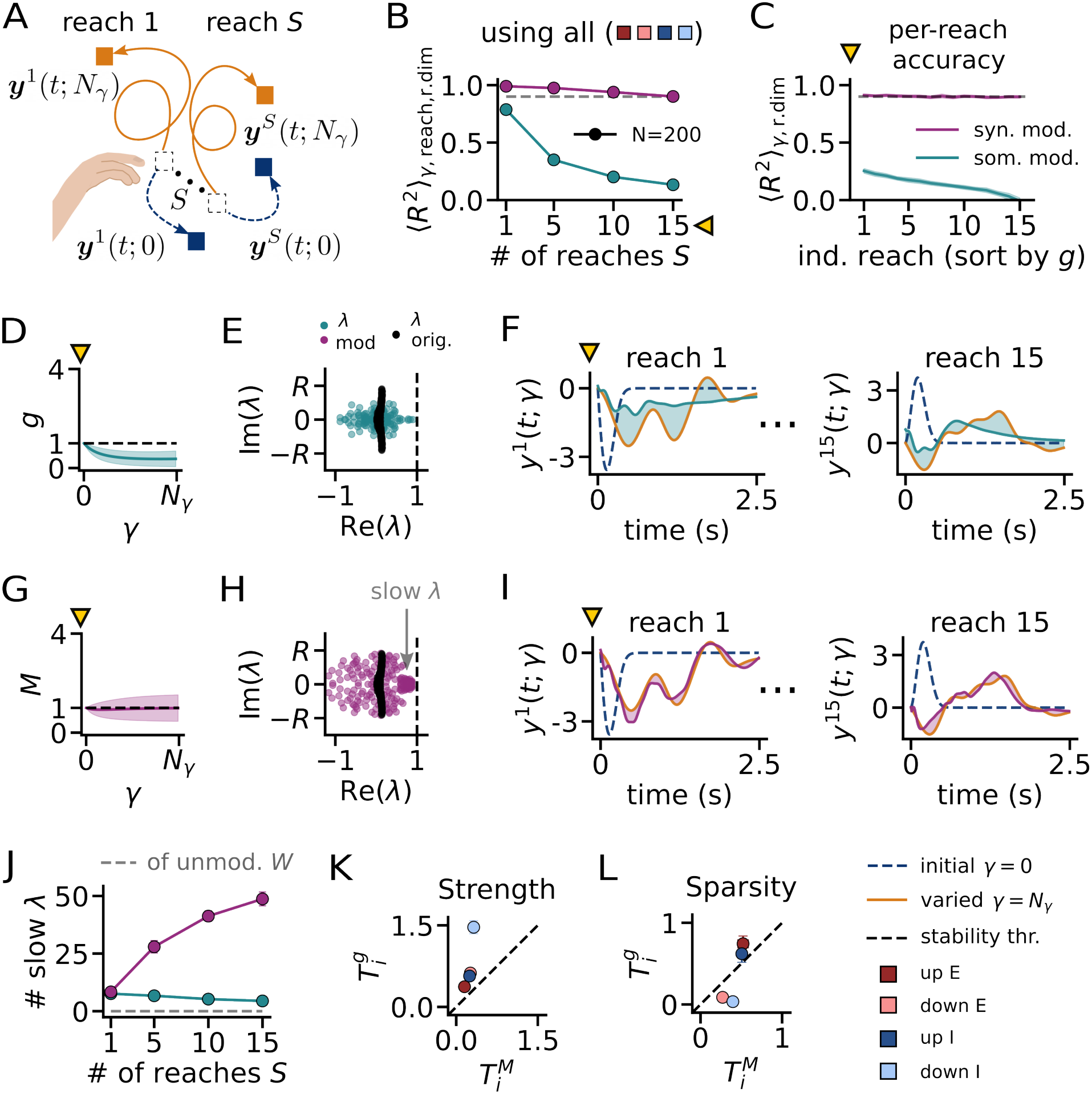
Constrained modulation for the reach adaptation task with multiple movements. **A:** Illustration of the variation of *S* distinct reaches, each associated with a specific initial condition (see Methods). In this task, using all four modulation channels, we optimize the modulation gains (***M*** *(γ*) or ***g*** *(γ*)) to facilitate adaptation of the network readout to target variation across all *S* reaches simultaneously. **B:** Adaptation accuracy (avg. over reaches, *γ* and readout dimensions) as a function of the number of reaches *S*. For each *S*, the activity profiles and susceptibilities of the four modulation channels were optimized jointly on all *S* reaches (*N* = 200, *m* = 30). **C:** Adaptation accuracy (avg. over *γ* and readout dimensions) of each individual reach, for the modulation optimized on *S* = 15 reaches (yellow triangle in B), with reaches sorted by the accuracy attained with somatic modulation. **D,G:** Average modulation gains across *γ*, shading indicates one s.d. **E,H:** Examples of the modulated connectivity eigenspectrum (for *γ* = *N*_*γ*_). Arrows indicate the region with eigenvalues corresponding to the task-relevant slow modes (Methods). **F,I:** Examples of readout adaptation under somatic (teal) and synaptic (purple) modulation, from the initial reach (blue, dashed) to the target (orange), shown for one readout dimension and two different reaches; shading indicates the error. Panels **D-I** correspond to a single network. **J:** Average number of slow-mode eigenvalues (in the task-relevant region for *γ* = *N*_*γ*_) of the modulated connectivity *W*_mod_, reported for different numbers of reaches *S*. **K-L:** Average strength and sparsity of the susceptibility matrices *T*_*i*_, compared between somatic ***g*** and synaptic ***M*** modulation. Error bars indicate one s.d.

As in the single-reach setting, somatic modulation relied primarily on down-scaling, with the average modulation gains remaining below one across variations *γ* (Fig.7D). Synaptic modulation, on the other hand, maintained a more balanced modulation effect, with the average modulation gains across *γ* close to one (Fig.7G).

For both modes, the modulated eigenspectrum contained eigenvalues with large real and small imaginary parts, corresponding to the slow, low-frequency modes needed for adaptation to the largest *γ* = *N*_*γ*_ (Fig.7E,H). For a single reach, both modes placed a similar number of eigenvalues in this task-relevant region of slow modes, but they diverged as the number of reaches *S* grew (Fig.7J). With more reaches to adapt at the same time, synaptic modulation moved more and more eigenvalues into this region, providing a larger repertoire of slow modes that the readout can combine to fit different targets^86^. Somatic modulation, in contrast, placed fewer eigenvalues in this region as *S* grew, so fewer slow modes had to serve more reaches. This likely limited the flexibility of somatic adaptation, consistent with its drop in accuracy with *S* (Fig.7B): for *S* = 15, somatic mode reproduced the targets only coarsely (Fig.7F), whereas synaptic modulation captured them more accurately (Fig.7I).

Both modes relied predominantly on down-scaling channels, whose susceptibilities *T*_*i*_ were stronger and denser than those of the up-scaling types (Fig.7K–L). Synaptic modulation, however, used weaker and sparser down-scaling susceptibilities than somatic, while facilitating accurate adaptation across many reaches, which was unattainable by somatic modulation.

## III. Discussion

Adaptation of cortical dynamics is often thought to be accomplished through neuromodulation, but the underlying targets and mechanisms remain unclear. Here, we compared two possible modes of neuromodulation – somatic, i.e., changes in neuronal response functions, and synaptic, i.e., changes in synaptic efficacies – in a simple movement control task, where our network served as a model of the motor cortex. Motivated by recent evidence that the motor cortex exerts control over high-dimensional outputs^4^, we tested how well each mode of neuromodulation could facilitate adaptation along multiple readout dimensions simultaneously. We supposed that somatic modulation would be too coarse-grained to support simultaneous adaptation across many dimensions, while synaptic modulation could meet that demand through finer-grained control.

Our results confirmed this: synaptic mode matched or outperformed somatic, with the accuracy gap between them widening as readout dimensionality *m* increased and network size *N* decreased. A possible explanation is that smaller networks have less expressive dynamics, making somatic modulation too blunt a tool to reshape neuronal activity when many readout dimensions must be controlled simultaneously. Synaptic modulation suffered from no such impairment and could effectively rewire the network to perform a new task, but its advantage relied on the large number of synapses it could modulate independently. When we restricted synaptic modulation to as many synapses as there are neurons, its performance remained below that of somatic modulation and depended crucially on the choice of modulated synapses. In vivo, however, the two modulation modes are more likely to complement each other^40,46^ than act in isolation. Indeed, when combined, the two modes (both restricted to *N* targets) can work in synergy and outperform either mode alone (Fig.S7A). We interpret their interaction as the somatic mode providing coarse control over all neurons and stabilizing the fine-grained adjustments of synaptic modulation (Fig.S7B,C). However, the accuracy advantage of joint modulation over the synaptic mode with matched 2*N* targets became negligible as network size increased (*N* = 200, Fig.S7A), demonstrating that synaptic modulation could also act alone, when it can target enough synapses. This observation also suggests another, intermediate solution, where synaptic modulation acts on many synapses but in an imprecise manner, for example, driving them through a few shared signals instead of tuning each synapse individually.

Indeed, when synaptic modulation was free to target all synapses (Fig.3), it consistently required smaller, lower-dimensional gains. This is reminiscent of volume transmission by neuromodulators^87–91^, in which diffuse, low-concentration release acts on many synapses at once. Building on this view, we express modulation gains as the combined action of several latent neuromodulators (components), each acting on all neurons or synapses with a single activity profile – a function of the movement variation degree *γ*. The effect of a neuromodulator is heterogeneous across neurons or synapses, which we encode as a susceptibility pattern, fixed across *γ*. Recovering the profiles and susceptibilities from already learned modulation gains revealed that synaptic mode required fewer components than somatic to facilitate accurate adaptation. This economy concerned only the number of components, not the total number of parameters: each synaptic susceptibility pattern carried up to forty times more fixed parameters than a somatic one.

We then optimized both activity profiles and susceptibilities directly, constraining each component to a single *modulation channel* – determined by the target cell type (excitatory or inhibitory) and modulation direction (up- or down-scaling). These constraints did not reflect the biology, where a single neuromodulator can act on several cell types (excitatory or inhibitory) with different modulation effects through co-expressed receptors^64,72,73^. Instead, they can be viewed as splitting a single neuromodulator into separate channels with specific receptor-defined actions attributed to the specific cell types^92^. In our networks these constraints made the effect of each channel more interpretable; applying each channel independently uncovered a specific weakness of somatic modulation: it failed to adapt neural dynamics through up-scaling alone, regardless of whether the excitatory or the inhibitory population was targeted.

To see whether we could rescue somatic modulation, we progressively constructed a more complex neuromodulator with multiple channels that share a single activity profile. Adding a second channel allowed the neuromodulator to act simultaneously on both cell types in the same or opposite directions, and combining all four channels allowed it to up- or down-scale any neuron (Fig.S9). What is more, giving each channel its own activity profile allowed the final modulation gain to change non-monotonically – for example, following an inverted-U relationship with *γ*. Each of these steps brought the somatic mode closer to the accuracy threshold, but not above it (Fig.S9C).

Precise somatic adaptation thus required more independent channels than the four considered here, thereby suggesting the need for several independent neuromodulators to act together. This observation is in line with the larger number of latent components needed to reconstruct optimized somatic gains (Fig.5E). On the other hand, a single synaptic modulation channel sufficed for accurate adaptation, especially when it targeted inhibitory synapses, which by construction outnumber excitatory synapses about four to one (Methods). This advantage of inhibitory synapses decreased with network size *N*, as more excitatory synapses became available for control (Fig.6Ci-iii).

Several limitations point to possible extensions of this work. We studied modulation of stability-optimized circuits (SOC) with equal numbers of excitatory and inhibitory neurons, and inhibitory connectivity that is four times denser than excitatory (Methods), which makes the circuit architecture differ from the reported cortical statistics^93^. Such architectural choices allowed for both successful stability optimization and realistic neural activity, but could have biased the comparison between modulation modes, especially with respect to the effectiveness of modulating inhibitory synapses. Furthermore, our study focused on a reaching task in which transient neural dynamics drove a multidimensional readout simulating muscle activity^56,57^. Thus, the effects of somatic and synaptic modulation in more biologically realistic networks and in other tasks remain to be tested, which is beyond the scope of this work. Finally, we used gradient-based optimization to provide modulation with maximum flexibility and to remain agnostic about the underlying learning rules of neuromodulatory signals. Future work could extend these results to more biologically plausible settings by incorporating, for example, neuromodulator diffusion^94^ or interactions of neuromodulation with synaptic plasticity^95,96^. Our ideas and methodology could also be extended more broadly, for example, to continual learning in different architectures^97^, context-dependent decision making^10^, and memory recall^60^.

Overall, our work contributes to the growing literature on flexible control of neuronal dynamics and the role of neuromodulation in it. We demonstrated that synaptic neuromodulation is a more flexible alternative to somatic. By leveraging the high dimensionality of the synaptic space, synaptic mode could exert low-dimensional control over the network. This interpretation parallels the organization of biological neuromodulation, where a few neuromodulators act on the network through distributed receptors, with heterogeneous effects. We suggest that biology may have converged on this organization exactly because it exploits the kind of low-rank, distributed control structure our work outlined.

## IV. Materials and Methods

### IV.A Neural dynamics

We model the activity ***x*** *(t*) ∈ ℝ^*N*^ of *N* neurons (*N*_*E*_ excitatory and *N*_*I*_ inhibitory) according to Eq. 4, integrating it with the fixed-step Runge-Kutta (rk4) method^98^, starting from a specific initial condition ***x***_0_ which corresponds to a movement onset^57^. *W* is the synaptic connectivity matrix, *τ* is a time constant, and the function *f* translates neuronal activity ***x****(t*) into firing rates, relative to the baseline rate *r*_0_ and the maximum rate *r*_max_ (Eq. 5). We choose *N*_*E*_ = *N*_*I*_ = *N*/2, *τ* = 200 ms, and *r*_0_ = 20 Hz and *r*_max_ = 100 Hz^56,59^.

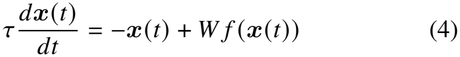

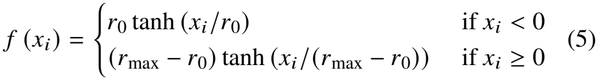

### IV.B Connectivity matrix

We build the synaptic connectivity matrix *W* using the stability-optimized circuit (SOC) algorithm^57^. All synaptic connections in *W* obey Dale’s law^58^: synapses of excitatory neurons are constrained to be positive (first *N*_*E*_ columns of *W*), and synapses of inhibitory neurons are constrained to be negative (the last *N*_*I*_ columns of *W*). The synaptic weights *W*_*i j*_ are initialized such that *W* has an approximately circular eigenspectrum^99^ with radius *R* = 10. The excitatory connections are then initialized as 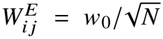 and inhibitory connections as 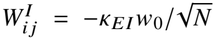, where 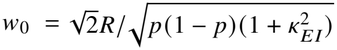, *κ*_*EI*_ = 3, and *p* = 0.1 (density of synaptic connections). The network with such initialized connectivity is then stabilized by minimizing the smoothed spectral abscissa (SA) of *W* w.r.t. inhibitory synapses (excitatory remain intact), until *α* (*W*)≤ 0.15. As a result, the density of inhibitory connections reaches approximately 40%, and the average absolute inhibitory weight is 25% smaller than excitatory. Inhibitory synapses therefore make up about 80% of all synapses 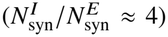, and the total number of synapses is *N*_syn_ ≈ 0.25 *N*^2^. Across different stability-optimization trials we select networks with the smallest maximum inhibitory weight. For such optimized *W* (SOC), we identify *S* initial conditions 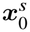 that elicit the largest transient dynamics; these initial conditions are later optimized together with the readout to fit the initial target (Section IV.F).

### IV.C Modulation model

We use one of the two modes of neuromodulation: somatic modulation, changing the response function *f* of individual neurons with gains ***g*** ∈ℝ^*N*^, or synaptic modulation, changing the strengths of individual synapses with gains 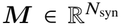. When applied to neural dynamics (Eq. 4), the somatic gains vector ***g*** is translated into the diagonal matrix *G* = diag {***g***_1_, …, ***g***_*N*_} (Eq. 6), and the vector of synaptic gains ***M*** is translated into the sparse matrix *M* rescaling synaptic connectivity *W* element-wise (Eq. 7). The approximate linear dynamics under modulation are obtained by linearization around the fixed point ***x*** = 0. Notably, when network dynamics are linearized (Eq. 6), somatic modulation can be viewed as a special case of synaptic modulation, which we refer to as translating somatic gains into synaptic space. This can also be interpreted as assigning each synapse the somatic gain of its presynaptic neuron, i.e., modulating a neuron scales all of its outgoing synapses equally.

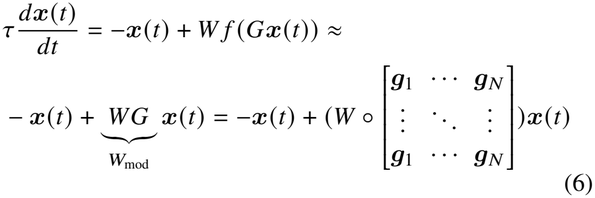

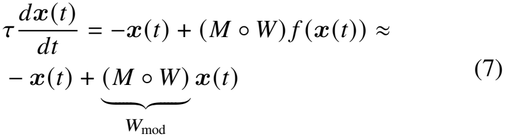

Modulation gains are obtained from learnable modulation parameters ***θ*** of the same size, by applying the nonlinear function *h* element-wise (Eq. 8), such that ***M*** = *h*(***θ***^*M*^) for synaptic and ***g*** = *h*(***θ***^*g*^) for somatic gains. The function *h* implements two crucial constraints. First, it ensures that the gains are non-negative, thereby preserving the Dalean structure of the network. Second, negative parameters are mapped to the range (0, 1), which corresponds to a down-scaling effect of modulation gains, while positive parameters are mapped to the range (1, 4), which corresponds to an up-scaling effect. We choose the upper limit *h*_max_ = 4 of modulation gains^56^, and the parameters *a* = 2.5 and *b* = log (*h*_max_−1)/*a* to ensure that *h*(0) = 1, corresponding to the absence of modulation.

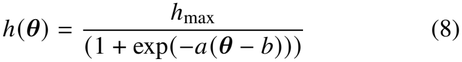

The magnitude |***θ***_*i*_ | reflects how far the parameter deviates from zero, either towards up-scaling (***θ***_*i*_ > 0) or down-scaling (***θ***_*i*_ < 0). We define the modulation strength of a gain pattern *h* (***θ***) as the average absolute value of the nonzero modulation parameters ***θ***. To compare modulation strength between two modes, we translate somatic modulation gains into the corresponding synaptic ones (Eq. 6). Furthermore, to calculate the eigenspectrum of the modulated network connectivity *W*_mod_, we assume the linearized dynamics of (Eq. 6 and Eq. 7), where *W*_mod_ = *WG* for somatic modulation and *W*_mod_ = *M*◦ *W* for synaptic modulation.

### IV.D Random modulation

To assess the impact of modulation on neural dynamics independently of the task (Fig.S1), we use random modulation gains with a fixed strength *ϵ*. First, we sample random modulation parameters from a Laplace distribution, ***θ***_*i*_ ~ Laplace (0, 1), and normalize ***θ*** to ensure its strength equals *ϵ*. If random modulation gains *h* (***θ***) do not destabilize network dynamics (SA of the modulated connectivity *α* (*W*_mod_) < 0.99), we simulate neural dynamics starting with the most amplifying^57^ initial condition ***x***_0_, corresponding to an unmodulated connectivity matrix *W*. Then, we quantify the average impact of random modulation on neural dynamics as mean squared error (MSE) between unmodulated and modulated dynamics. To quantify the impact of random modulation on readout, we pool the excitatory firing rates of all modulated simulations, z-score the rate of each neuron, and compute the number of principal components explaining 95% of the variance. We visualize the overall effect of random modulation on the connectivity eigenspectrum (contour lines in Fig.S1 and Fig.S8) as the outer boundary of the eigenvalue distribution comprised of eigenspectra under different random modulations. To do so, we apply a Gaussian kernel density estimator to the eigenspectra *λ* (*W*_mod_) across different random modulations of fixed strength and select the outer boundary corresponding to the level exceeded by 99% of the eigenvalues.

### IV.E Target muscle activity and reach adaptation task

The target activity ***y***(*t*) is an *m*-dimensional signal of duration 2500 ms, with a sampling rate of 100 Hz, that emulates muscle electromyogram (EMG) activity during reaching^56,59^. We generate each dimension ***y***_*i*_ (*t*) by randomly sampling it from a Gaussian process (GP) with kernel *K*, and parameters *σ*_0_ = 100 and *l* = 250 (Eq. 9). To ensure that all dimensions are sufficiently different, we enforce that the pairwise Pearson correlation between them is below 0.7 at *γ* = *N*_*γ*_. Finally, we normalize all ***y***_*i*_ (*t*) to unit s.d. over time. By repeating this procedure for *S* random seeds, we create up to *S* = 20 qualitatively similar but quantitatively different target activities ***y***^*s*^ (*t*), 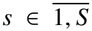 (Fig.S2), each representing a different *m*-dimensional reaching movement (reach), associated with a unique initial condition 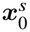 from which network dynamics unfold. In modulation experiments we use at most *S* = 15 (Fig.7) and at least *S* = 2 (Section IV.F).

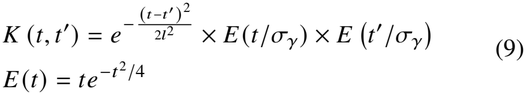

To model the reach-adaptation task, we introduce gradual variation in each dimension *i* of a target reach 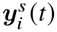. The degree of change is governed by a single parameter *γ*, which sets how much a novel target reach ***y***^*s*^ (*t*; *γ*) is varied from an initial one ***y***^*s*^ (*t*; *γ* = 0). We implement this by linearly increasing kernel parameter *σ*_*γ*_ with 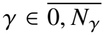, from *σ*_0_ = 100, corresponding to short and simple reaches, to 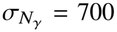, corresponding to long and complex reaches. Thus, by increasing *γ* (and hence *σ*) from 0 to *N*_*γ*_ = 99, we generate 100 reaches with progressively increasing complexity. We also vary the difficulty of the reach adaptation task, by selecting a different number *m* of readout dimensions (Fig.S2).

### IV.F Network readout and initial reaching task

We compute network readout ***ŷ***(*t*) ∈ ℝ^*m*^ as a linear mapping from excitatory firing rates, calculated as *f* (*G*^*E*^***x***^*E*^ (*t*)) for somatic modulation, and *f* (***x***^*E*^ (*t*)) for synaptic (*E* stands for an excitatory subset):

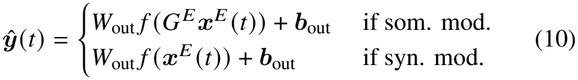

To estimate how accurately the readout reproduces target activity, we use the coefficient of determination 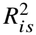 (Eq. 11), calculated independently across different readout dimensions *i* and different reaches *s*. Unless stated otherwise, an average value over *i* and *s* is reported (denoted as *R*^2^).

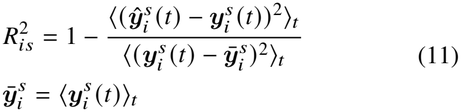

To ensure that a network can perform several initial reaches ***y***^*s*^ (*t*; *γ* = 0), 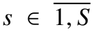 without modulation, we jointly optimize previously selected initial conditions 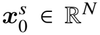 (Section IV.B), readout weights matrix 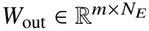 and the bias term ***b***_out_ ∈ ℝ^*m*^, by minimizing MSE between a readout ***ŷ***^*s*^ (*t*) (for initial condition 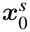) and an initial target ***y***^*s*^ (*t*; *γ* = 0). The readout weights are constrained to be non-negative as they correspond to projections from the excitatory population, and magnitudes of the initial conditions are set to 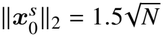. To ensure robustness of the readout to small perturbations in dynamics, we add Gaussian noise with SNR = 30 dB to an initial condition ***x***_0_. For each network, we rescale the targets ***y***^*s*^ (*t*; *γ*) such that the s.d. over time of the initial target ***y***^*s*^ (*t*; *γ* = 0) matches that of the network activity started from 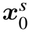. Once optimized (for *m* = 30), the initial conditions, readout weights, and the bias remain fixed. We can then vary the number of readout units *m* by selecting the first *m* rows of *W*_out_ and *m* entries of ***b***_out_. For each network size *N*, we choose the number of reaches *S* for which the median of the min_*i,s*_ 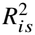 (min. accuracy over readout dimensions *i* and reaches *s*) across network instances is at least 0.98 (Fig.S3). For this *S*, we select the ten network instances with the highest min_*i,s*_ 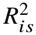. Unless stated otherwise (Fig.7), for each *N* we use the first *S*_min_ = 2 reaches, which all network sizes *N* can reliably support.

### IV.G Readout and SA sensitivity to modulation parameters

To quantify how strongly the modulation of a single synapse (*i, j*) or neuron *j* affects network stability and readout, we compute two sensitivities with respect to the modulation parameters 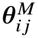 or 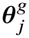. The SA sensitivity is the derivative of the spectral abscissa of the modulated connectivity, *α*(*W*_mod_) = max_*k*_ {Re(*λ*_*k*_)}, i.e., 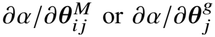. The readout sensitivity is the derivative of each readout dimension (Eq. 10), 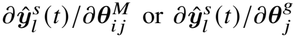, along the dynamics started from 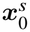. To obtain a scalar sensitivity per synapse (or neuron), we take the norm over the *T* time points and average the result over all readout dimensions *l* and reaches *s* (Fig.S4, Fig.S5). All derivatives are computed with automatic differentiation^100^ at the baseline (***θ***^*g* or *M*^ = 0, *W*_mod_ = *W*) and are first-order quantities that do not describe the effect of large modulation gains. The SA sensitivity depends only on *W* and is therefore the same for all reaches *s*; it is also the exact derivative of *α*, which differs from the gradient of the smoothed spectral abscissa used to optimize the SOC networks (Section IV.B).

### IV.H Optimization of modulation parameters

To modulate the network so that it accurately reproduces all reach variations in the reach adaptation task, the modulation gains must have distinct values for each *γ*. Yet, smooth variation of the target with *γ* suggests that modulation gains should vary smoothly with *γ* as well. Towards this end, we construct modulation parameters ***θ***(*γ*) as radial basis functions (RBF) over *γ* (Eq. 12), where *w*_*ij*_ are learnable parameters and subtracting *ϕ*_*j*_ (0) ensures ***θ***_*i*_ (0) = 0 (no modulation). Here, the index 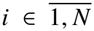 for somatic modulation and 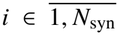 for synaptic. We refer to this model as unconstrained modulation throughout the text. The modulation profile ***θ*** (*γ*) over *γ* of each neuron (or synapse) is controlled by 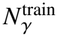 learnable parameters. The centres *γ* _*j*_ are 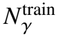 equally spaced values between 0 and *N*_*γ*_ with spacing Δ*γ*, and the width is *σ*_*R*_ = 2Δ*γ* ≈ 4. The training range consists of the centres rounded down to integers (including *N*_*γ*_), and the validation range of the integer midpoints between neighbouring training values.

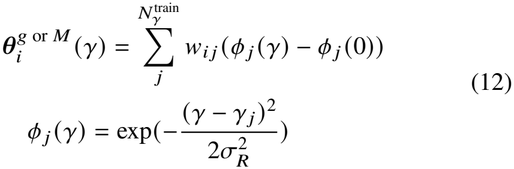

We optimize parameters *w*_*ij*_ with backpropagation through time, minimizing MSE between the readout activity of the modulated network and the target signal for all *γ* from the training range. To ensure stability of the modulated dynamics, we penalize the spectral abscissa of the modulated connectivity *α* (*W*_mod_ (*γ*)) with a term *L*_*α*_ (*α*) = Softplus (*α* – 1) = ln (1+ *e*^*β*(*α*−1)^)/*β*, where *α* = 1 indicates instability. The choice of *β* = 50 ensures a sharp transition from near-zero value when *α* ≪ 1, to a value *L*_*α*_ (1) = 0.014. This penalty term, calculated for a subset of *γ*′, was sufficient to ensure stability for most of the modulated networks in our simulations. We used *λ*_*α*_ = 10 and all training *γ*′ for unconstrained modulations (RBF), whereas *λ*_*α*_ = 1 with only five equidistant *γ*′ sufficed for constrained models (see Section IV.M). The final loss function used in optimization:

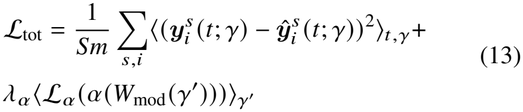

We perform optimization using the PyTorch framework^100^ and the Adam optimization algorithm^101^ with a learning rate 1*e*-3 until the *R*^2^ averaged across validation *γ* reached 0.99 or did not improve by more than 1*e*-3 for 1000 iterations, and we keep the modulation parameters with the best validation *R*^2^. Unless stated otherwise (Fig.7), modulation parameters are optimized for a single reach 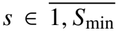 at a time, with SNR = 30 dB Gaussian noise added to 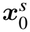 (no noise added in sparsification and SVD analyses). Throughout the paper, we report *R*^2^ on the validation range of *γ* as adaptation accuracy.

### IV.I Sparsification of the optimized modulation gains

For each reach adaptation task, we stack optimized modulation gains (***g***(*γ*) or ***M*** (*γ*)) row-wise across all task variations 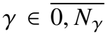, which yields a matrix of modulation gains: 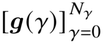 with shape [(*N*_*γ*_ + 1) × *N*] for somatic modulation, and 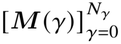 with shape [(*N*_*γ*_ + 1) × *N*_syn_] for synaptic modulation. Each column of such a matrix corresponds to a neuron or a synapse. Since individual modulation gains are obtained by applying a nonlinear function *h* element-wise to modulation parameters, a matrix of gains corresponds to a matrix of modulation parameters (Θ^*g*^ for somatic or Θ^*M*^ for synaptic modulation) of an equivalent size. We sparsify a modulation gain matrix by setting individual entries (Step 1) or entire columns (Step 2) to one (absence of modulation). This is equivalent to setting the corresponding entries in a matrix of modulation parameters to zero.

Step 1. Entry-wise sparsification: we sort individual gains by their modulation strength (absolute value of a corresponding modulation parameter), and set all gains with strength below the *p*-th percentile to one (exclude), regardless of which neuron, synapse, or degree of variation *γ* they correspond to. As *p* increases, the average adaptation accuracy provided by a sparsified matrix of gains decreases relative to the baseline value, provided by an original gain matrix. We define *p*^*^ as the maximum percentage of individual gains that could be excluded while maintaining the drop in adaptation accuracy below the tolerance *ϵ*_*R*^2^_ = 1*e*-2. The value *p*_column_ denotes the fraction of excluded gains across all *γ* for each neuron or synapse. To compare the total amount of synaptic gains excluded after sparsification with *p*^*^, and the strength of remaining gains, between the modulation modes, we map the somatic modulation gains into the synaptic space (Section IV.C).

Step 2. Column-wise sparsification: we rank columns (each corresponds to a neuron or synapse) of a sparsified modulation matrix by their *p*_column_ values and exclude *q*% with the largest *p*_column_ values (by setting gains to one for all *γ*). As in the first step, we define *q*^*^ as the maximum percentage of neurons or synapses that can be excluded with a drop in adaptation accuracy below *ϵ*_*R*^2^_, relative to the accuracy after the first step.

### IV.J Restricted synaptic modulation of *N* synapses

To restrict synaptic modulation to *N* synapses, we select them from the optimized synaptic gains *M*(*γ*), by assigning every synapse a score score_*ij*_ (Eq. 14), defined as the magnitude of its weight change caused by modulation, accumulated over the training range of *γ*:

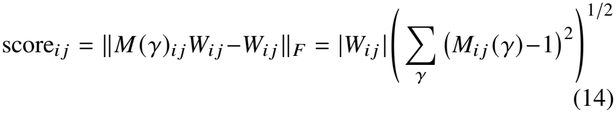

We apply this score to different optimization trials 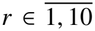, for a single combination of a network, readout dim. *m* and reach *s* (Section IV.N), obtaining the top (or bottom) trial masks *C*_*r*_, which indicate the position of *N* synapses with the largest (or smallest) scores score_*i j*_. Then, we quantify the consistency of the masks across pairs of trial masks (*r, r*′) with the Jaccard index 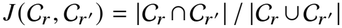, averaged over all pairs. Since the top and bottom masks contain different fractions of inhibitory synapses (Fig.S5C), we compare their Jaccard index with the chance level derived for random masks of the same composition. The final, consensus mask *ℳ*_*c*_ then contains the *N* synapses that appear in the largest number of trial masks, and corresponds to a combination of a network, a reach *s* and a readout dimensionality *m*. The restricted synaptic modulation is optimized as in Section IV.H, but only for the *N* selected synapses.

### IV.K Joint somatic and synaptic modulation

To combine two modes of modulation (Fig.S7), we jointly optimize the somatic mode of all *N* neurons and the synaptic mode restricted to *N* synapses of a top mask (Section IV.J), with the same parameterization (Eq. 12) and loss (Eq. 13) as for each mode alone. The modulated dynamics are:

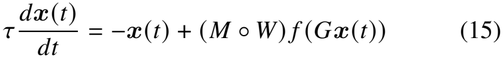

with the linearized modulated connectivity *W*_mod_ = (*M* ◦ *W*)*G* used for the stability penalty. The joint modulation thus modulates 2*N* targets; as a control with the same number of targets, we restrict synaptic modulation alone to the top 2*N* synapses. To assess the contribution of each part of a joint solution, we evaluate it without re-optimization after setting either its somatic or its synaptic gains to one, and report the resulting decrease in accuracy 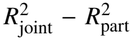 (avg. over *γ* and readout dimensions), together with the SA of the connectivity modulated by the remaining part at the largest *γ* = *N*_*γ*_ (Fig.S7B-C). To test whether the somatic part of a joint solution is tuned to keep its synaptic part stable, we replace the synaptic part with random gains of the same strength (Section IV.D), and compare the SA of the modulated connectivity at *γ* = *N*_*γ*_ with that of the original joint solution (Fig.S7C).

### IV.L Singular value decomposition of modulation gains

To express modulation gains across all *γ* as the combined action of a few latent neuromodulators with activity profiles ℓ_*i*_ (*γ*) and susceptibility patterns 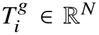 for somatic modulation and 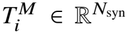 for synaptic modulation (Eq. 2), we apply singular value decomposition (SVD) to the sparsified matrices of modulation parameters Θ^*g*^ or Θ^*M*^ (see Section IV.I). As a result, each matrix of modulation parameters is represented as a product *U*Σ*V*^⊤^. The columns of *U* and rows of *V*^⊤^ are orthonormal, and Σ is a diagonal matrix containing non-negative singular values σ_*i*_ in decreasing order.

We obtain a *k*-rank approximation of a modulation parameter matrix by retaining only the *k* largest singular values and setting the rest to zero: 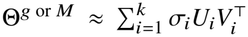. Modulation gains are then obtained via the element-wise mapping *h* (Θ^*g* or *M*^), thereby approximating the original modulation gains as the joint action of *k* latent neuromodulators (Eq. 3). We restricted *k* to *k*_max_ = 25, at which the original adaptation accuracy was approximately recovered (up to 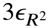 error) across all conditions (not shown). To quantify how easily the matrix of original modulation parameters can be approximated with *k* components, we used the steepness of the singular value decay, measured by the normalized entropy^71^ *H*(σ) of the first *k*_max_ singular values (Eq. 16), where *H* (σ) = 0 corresponds to only the first singular value being nonzero.

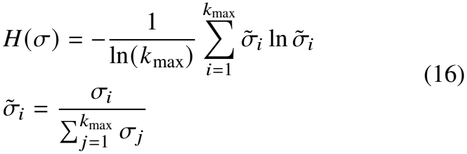

For each *k* ≤ *k*_max_, we approximated the modulation gains matrix with *k* components and evaluated the performance on the reach adaptation task as the average ⟨*R*^2^ (*k*)⟩_*γ*_ over all *γ*. We defined *k*\* as the minimum *k* at which adaptation accuracy of the sparsified modulation gains is recovered within a fixed tolerance 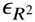. To compare *k*\* between modulation modes, we averaged it over the reaches and optimization trials of each network and used a paired comparison test across networks (Section IV.N). To quantify how quickly adaptation accuracy recovers as a function of *k*, we use the normalized area under the non-negative part of the *R*^2^(*k*) curve – AUC(*R*^2^(*k*)) (Eq. 17), where higher AUC indicates faster accuracy recovery with *k*.

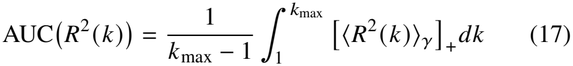

### IV.M Constrained modulation channels

We construct a constrained modulation model (Eq. 2) by introducing four types of channels. Each type *i* corresponds to a combination of the target population (excitatory or inhibitory) and the direction of the modulation effect (up- or down-scaling), both encoded in the susceptibility pattern *T*_*i*_ of this channel (fixed across *γ*). The values *T*_*i*_ are set to zero everywhere except the target population (e.g., excitatory neurons or synapses), where the values are learnable, but their sign is constant (positive for up-scaling and negative for down-scaling). The activity profile ℓ_*i*_ (*γ*) of each channel is constrained to be non-negative and to increase monotonically with 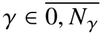 from zero to one, with a learnable curvature *κ*_*i*_ (Eq. 18).

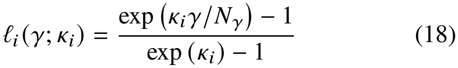

For each selected combination of channels (one or all four), we jointly optimize the curvatures *κ*_*i*_ and the nonzero entries of *T*_*i*_ as in Section IV.H, but without RBF, since ℓ_*i*_ (*γ*) are smooth by construction. We sparsify each *T*_*i*_ by excluding synapses or neurons from modulation similarly to Section IV.I. Then, we quantify the strength of *T*_*i*_ as the average absolute value, and sparsity as the fraction of zero entries, both within the target population. As before, to compare strength and sparsity between somatic and synaptic modulation, we translate neuronal susceptibilities into synaptic space (Section IV.C).

To test whether relaxing the restrictions of single channels improves somatic modulation (Fig.S9), we combine two different channels or all four – with a single shared activity profile ℓ(*γ*) (Eq. 18), but separate susceptibility patterns across channels. We also test whether a single set of four independent modulation channels can facilitate adaptation to *S* reaches at once (Fig.7). For each reach *s*, network dynamics start from a reach-specific initial condition 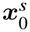 and should be adapted to different reach-specific targets ***y***^*s*^ (*t*; *γ*) (with dimensionality *m* = 30). We optimize a single set of *T*_*i*_ and *κ*_*i*_, while sharing them across all *S* reaches and averaging the loss (Eq. 13) over reaches. In the linearized dynamics (Eq. 6, Eq. 7), network activity, and hence the readout, is a linear combination of the time courses of the eigenmodes of *W*_mod_. The readout can therefore be adapted to a novel target by creating modes (via modulation) with a similar time course and frequency range as the target, and the more such modes there are, the more flexible the adaptation can be. To quantify how many such modes modulation provides at the largest *γ* = *N*_*γ*_ (Fig.7J), we count eigenvalues of *W*_mod_ in the region Re (*λ*) > SA_min_ and |Im (*λ*)| < 2, relevant for the adaptation task at *γ* = *N*_*γ*_. The first bound, SA_min_, is a lower reference for the SA attained by successful adaptation at *γ* = *N*_*γ*_ (Section IV.N); the second bound corresponds to frequencies |Im (*λ*)|/(2*πτ*) below 1.6 Hz, which contain 96% of the power of the targets at this *γ* (not shown).

### IV.N Statistics

For unconstrained modulation, we optimized either modulation mode across different network sizes *N* ∈ {50, 100, 200}, and readout dimensions *m* ∈ {5, 10, 20}. For each combination of *N, m*, we optimized modulation for the ten networks of a given size *N*, two reaches per network, and ten optimization trials per reach, which gives two hundred optimization trials per combination. For the constrained modulation we used only specific combinations of *N* and *m* and two optimization trials per reach. These combinations of *N, m* (except Fig.7) were obtained from unconstrained modulation results (Fig.3A), where both synaptic and somatic modulation achieved above-threshold adaptation accuracy 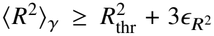, where 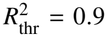 and 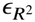 is the tolerance used in sparsification and SVD analyses). This ensured that the analyzed modulation parameters were meaningful and the comparison was fair, at the cost of excluding simulations where somatic modulation failed to provide accurate adaptation. To indicate an empirical minimal shift of the eigenvalues of *W*_mod_ sufficient for accurate adaptation, we use SA_min_ – 1st percentile of the SA at *γ* = *N*_*γ*_, computed over all above-threshold adaptation results. Furthermore, we excluded optimization trials where modulation destabilized the network (*α* (*W*_mod_) ≥ 1) for any *γ* (~ 2% for somatic and none for synaptic trials). We measure the dimensionality of the modulation gains as the number of principal components that explain 99% of the variance of the gains *h* (***θ*** (*γ*)) over all *γ*, without mapping somatic gains to the synaptic space. To compare two conditions (e.g. two modulation modes), we treat networks as independent units: for each network we average the metric over reaches and optimization trials and compute the paired difference between the two conditions. We then compute the 95% confidence interval of the mean difference across networks. A difference is marked as significant (∗) only if the interval lies entirely beyond a minimum effect size: 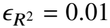 for the adaptation accuracy and 1 for the number of components *k*\*.

## V. Author contributions

IB, JCF and TPV conceived the study. IB developed and implemented the computational models and performed the simulations. IB and NC executed the analysis and interpretation of the results. IB produced the figures, which were edited by NC. IB and NC wrote the manuscript, with contributions from all authors. All authors read and approved the final manuscript. TPV supervised the project.

## VIII. Acknowledgments

We would like to thank William E. Podlaski, Everton J. Agnes, Chaitanya Chintaluri, Douglas F. Tomé, and the anonymous reviewers for their insightful comments and suggestions.

## Supplementary information

**Fig. S1.**
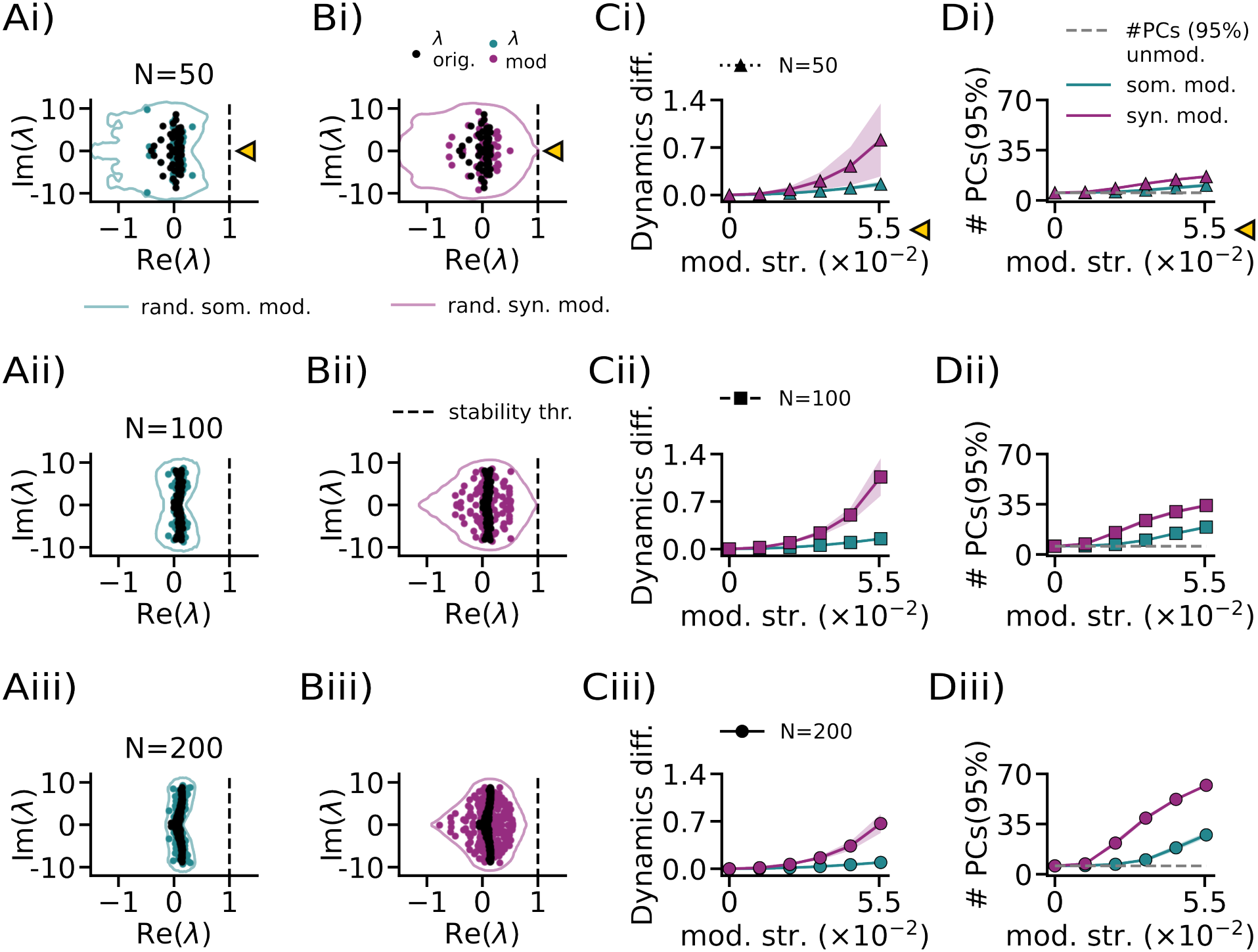
Random synaptic modulation strongly impacts neural dynamics. **A-B,i-iii:** Examples of the modulated connectivity eigenspectrum λ (*W*_mod_) under random somatic (*W*_mod_ = *WG*, teal) or synaptic (*W*_mod_ = *M* ∘ *W*, purple) modulation of equivalent strength, indicated by the yellow triangle in panels (C-D). Contour lines (rand. mod.) enclose 99% of the modulated eigenvalues under random modulations of the same strength, pooled over different networks (Methods). Eigenspectrum example of the unmodulated *W* is shown in black. **C,i-iii:** MSE between the original and modulated neural dynamics ***x* (** *t*) (avg. over modulations), reported across different modulation strengths. The yellow triangle indicates the modulation strength used in panels (A-B). **D,i-iii:** Dimensionality of the excitatory firing rates, measured as the number of principal components (PCs) explaining 95% of the variance across different instances of random modulation, reported across different modulation strengths. Dashed line: dimensionality of the unmodulated firing rates. In **C-D**, lines show the mean and shading one s.d. across ten networks.

**Fig. S2.**
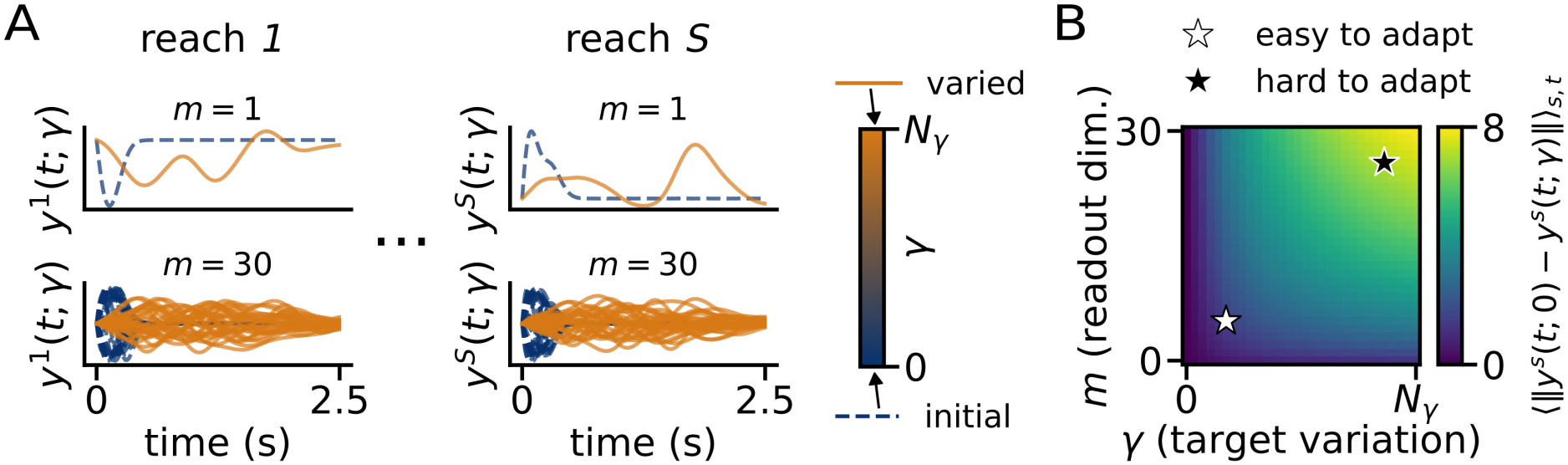
Dataset for reach adaptation task across *S* reaching movements. **A:** Examples of *S* independent target reaches. For each target reach, a readout dimensionality 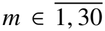 can be chosen (top: *m* = 1, bottom: *m* = 30). Each reach dimension is varied with *γ* to generate a range of novel reaches, from the initial ***y*** (*t*; *γ* = 0) (blue, dashed) to the most varied reach ***y*** (*t*; *γ* = *N*_*γ*_) (orange). **B:** Illustration of the adaptation difficulty w.r.t. *γ* and *m*: Frobenius norm of the difference between the initial reach ***y*** (*t*; *γ* = 0) and a target reach ***y*** (*t*; *γ*)(avg. over different reaches *s* and time *t*, see colorbar) shown across different combinations of *m* and *γ*.

**Fig. S3.**
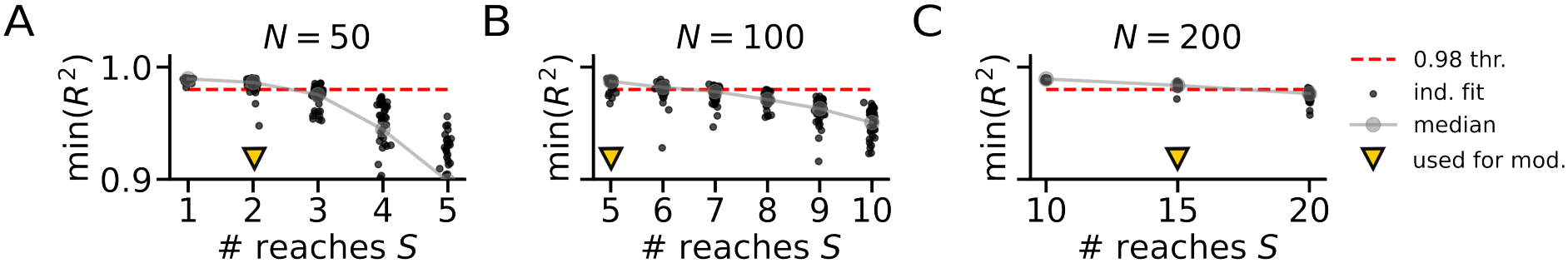
Selecting the number of supported reaches *S* per network size *N*. **A-C:** Minimal accuracy of the readout fit, min_*i*_, 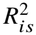over the *m* = 30 readout dimensions *i* and the *S* reaches *s*, after optimizing the readout weights *W*_out_, biases ***b***_out_ and initial conditions 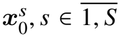, *S* of a network to recapitulate *S* initial reaches, each from its own initial condition (Methods). Dots: individual network instances; grey line: median across network instances; red dashed line: 0.98 threshold (Methods). The yellow triangle marks the number of reaches *S* that most of the networks of a given size could accurately fit (Methods); a subset of ten networks, fitted above threshold on the marked *S*, is then used in modulation experiments. Values below 0.9 are not shown.

**Fig. S4.**
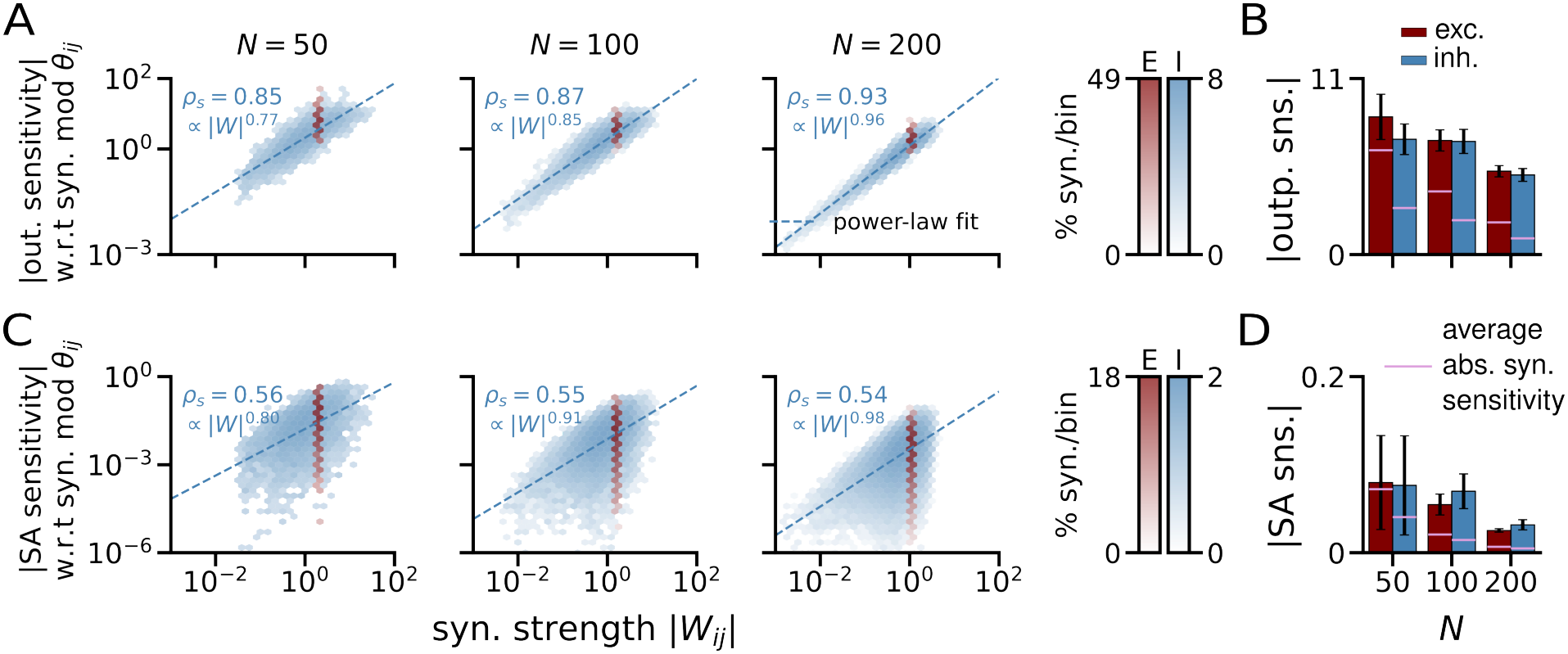
Sensitivity of the network readout and spectral abscissa to modulation. **A:** 2D histograms of the absolute readout (out.) sensitivity w.r.t. synaptic modulation parameters 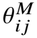 (Methods) against the absolute synaptic weight |*W*_*i j*_| (log–log axes, values are pooled over all networks of each size *N*). All excitatory synapses of a network have the same weight (Methods). Color: percentage of excitatory (red) or inhibitory (blue) synapses per histogram bin, normalized by the total number of excitatory or inhibitory synapses respectively. *ρ*_*s*_: Spearman correlation between |*W*_*i j*_| and the sensitivity of the inhibitory synapses. Dashed line: power-law fit to the inhibitory synapses. **B:** Absolute readout sensitivity w.r.t. somatic modulation parameters 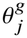, averaged over the excitatory (red) or inhibitory (blue) neurons, for different *N*. Pink lines: absolute synaptic sensitivity from **A**, averaged over the excitatory or inhibitory synapses. Bars indicate the mean and error bars one s.d. across networks of each *N*. **C-D:** Same as **A-B**, but for the spectral abscissa (SA) sensitivity (Methods).

**Fig. S5.**
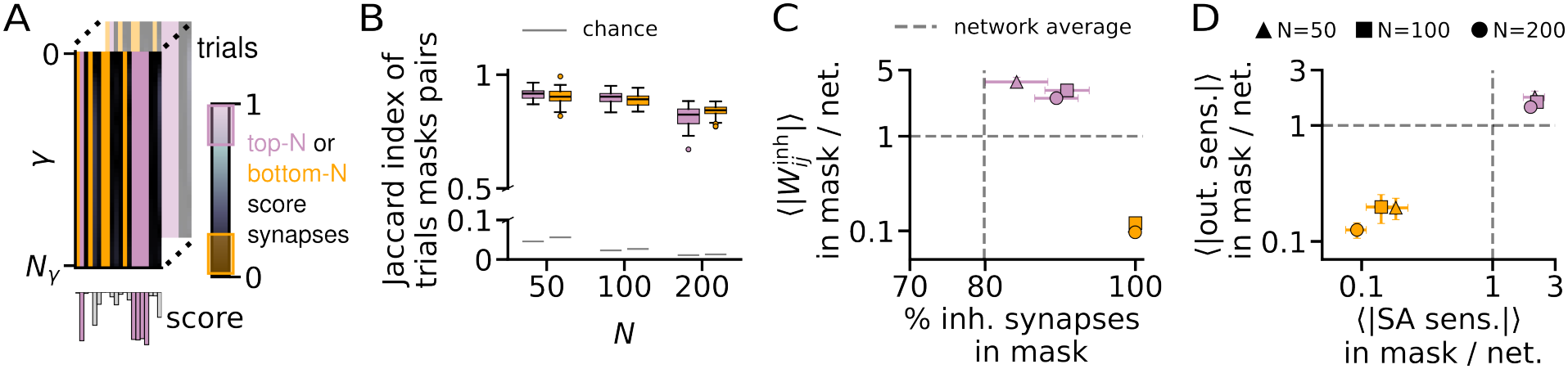
Identifying the *N*-synapse masks for restricted synaptic modulation. **A:** Illustration of the selection (mask) of *N* synapses, based on the synaptic modulation score (Methods) indicating the most (top) and the least (bottom) changed synapses under unconstrained synaptic modulation (Fig.3), for different optimization trials. The score is computed for each synapse over all *γ* (rows). Synapses (columns) of the top mask (*N* largest scores) are shown in pink, synapses of the bottom mask (*N* lowest scores) in yellow. The final mask (selection of the *N*-top or *N*-bottom synapses) is a consensus across masks derived from individual optimization trials. Such a final mask is identified for each pair of a network and a task, where a task is a combination of a reach *s* and a readout dimensionality *m*, i.e., the mask is both network- and task-dependent. **B:** Jaccard index measures overlap between pairs of masks that belong to the same network and task, but are derived from different optimization trials (Methods). The index is averaged over different pairs and reported for different network sizes *N*. Boxes correspond to the interquartile range of the average index (pooled over different networks); the dots indicate outliers and grey solid lines indicate the chance level, i.e., Jaccard index for random masks (Methods). High Jaccard index indicates consistency of the masks across trials, i.e., the same synapses contribute to the connectivity change the most (top), or the least (bottom) across trials. **C:** Average absolute weight |*W*_*i j*_| of the inhibitory synapses in the final masks, normalized by the average over all inhibitory synapses of the network (excl. mask), plotted against the average fraction of inhibitory synapses in the masks. Vertical dashed line: fraction of inhibitory synapses across all networks (approx. constant by construction, Methods). **D:** Average absolute readout (out.) sensitivity (Methods) of the synapses in the final masks against their average absolute SA sensitivity (Methods), both normalized by the average over all non-mask synapses of the network. Error bars indicate one s.d.

**Fig. S6.**
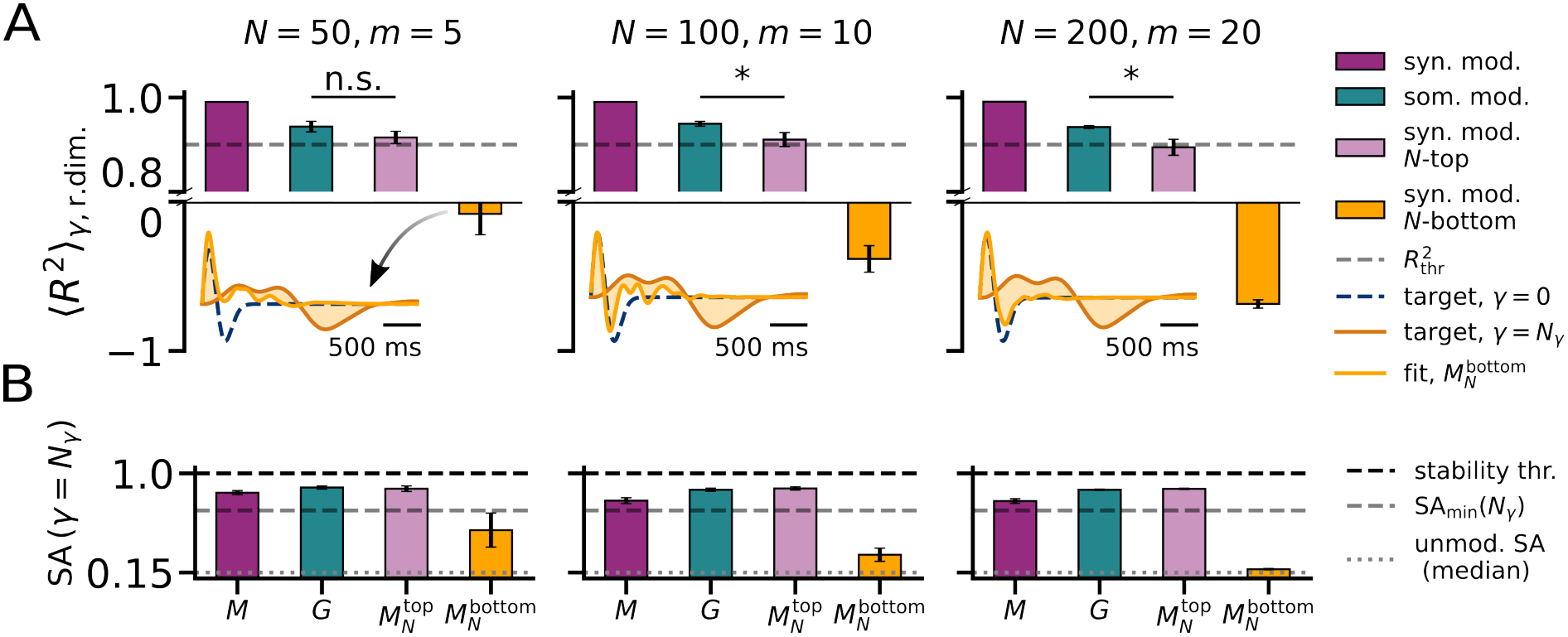
Accuracy and stability of synaptic modulation restricted to *N* synapses. **A:** Adaptation accuracy (avg. over *γ* and readout dim.) for synaptic modulation of all synapses (*M*, purple), somatic modulation (*G*, teal), and synaptic modulation restricted to the *N* synapses of the top (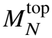, pink) or bottom (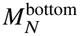, yellow) masks of Fig.S5 (Methods), for different combinations of *N* and *m*. Bars indicate the mean and error bars one s.d. across networks. Inset: example of the adaptation with the bottom masks (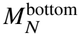, yellow) from the initial reach (blue, dashed) to the target (orange, solid), shown for one readout dimension and *γ* = *N*_*γ*_. Shading indicates the error. Grey dashed line: accuracy threshold 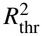, above which adaptation is considered accurate. **B:** Spectral abscissa (SA) of the modulated connectivity at *γ* = *N*_*γ*_ for the same results as in **A**. Dotted line: SA of the unmodulated networks (median over networks). Grey dashed line: minimal SA SA_min_ at *γ* = *N*_*γ*_ across all adaptation results with accuracy above 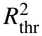 (Fig.3F, Methods). Black dashed line: SA = 1, above which the network is unstable.

**Fig. S7.**
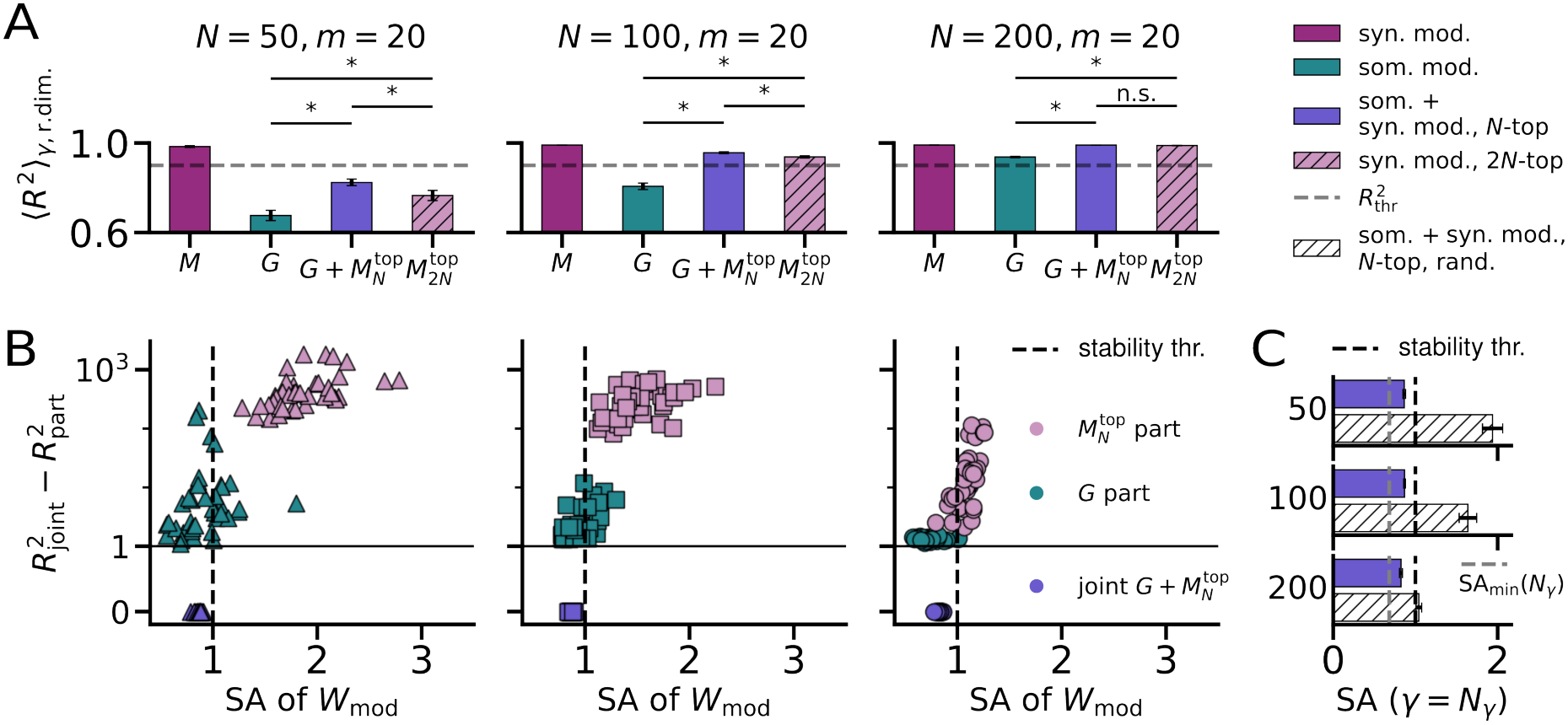
Somatic modulation combined with synaptic modulation of *N* synapses. **A:** Adaptation accuracy (avg. over *γ* and readout dim.) for *m* = 20 under synaptic modulation of all synapses (*M*, purple), somatic modulation (*G*, teal), somatic modulation combined with synaptic modulation of the top *N* synapses (*G* + 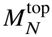, blue), and synaptic modulation of the top 2*N* synapses (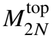, hatched pink), which has the same number of modulation parameters as 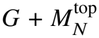. Bars indicate the mean and error bars one s.d. across networks. Grey dashed line: accuracy threshold 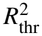, above which adaptation is considered accurate. **B:** Decrease of the adaptation accuracy 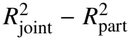 (avg. over *γ* and readout dim.) when only one part (*G* in teal, or 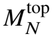 in pink) of the joint solution 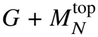 (blue, shown as a baseline) is retained, while the other is removed (without re-optimization). The accuracy decrease is shown against the spectral abscissa (SA) of the connectivity *W*_mod_ modulated by the remaining part, at the largest *γ* = *N*_*γ*_. **C:** SA of the network connectivity modulated by the joint solution (blue), compared to SA of the modulated connectivity when the synaptic part of the joint solution is randomized (Methods), but retains the same modulation strength (white, hatched). Values above one (black dashed line) indicate that randomization of the synaptic part increases SA of the modulated network beyond stability. Bars indicate the mean and error bars one s.d. across networks. Grey dashed line: minimal SA_min_ achieved for successful adaptation at *γ* = *N*_*γ*_ via unconstrained modulation (Fig.3F, Methods).

**Fig. S8.**
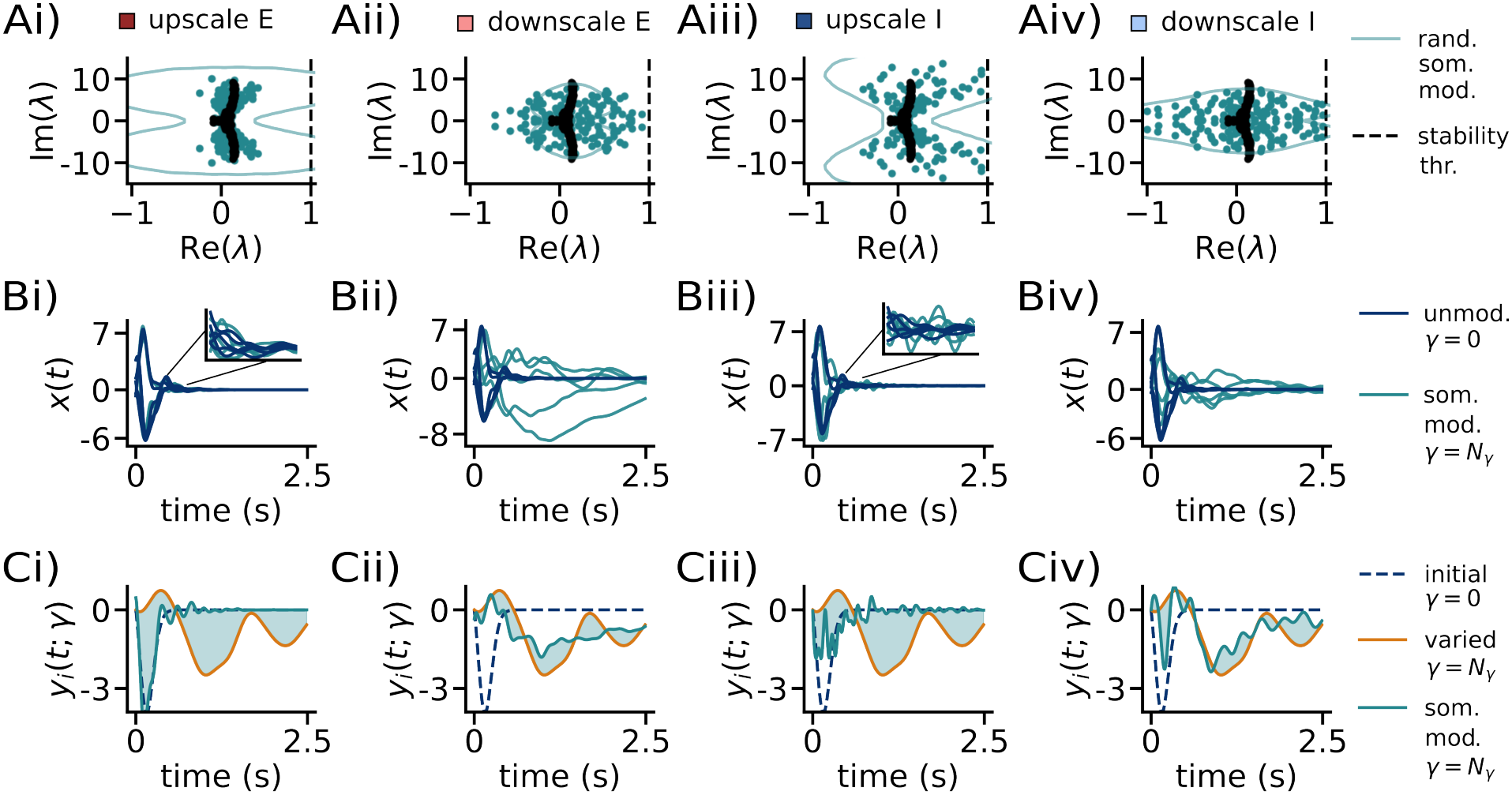
Effect of constrained somatic modulation on eigenspectrum and dynamics. **Ai-iv:** Eigenspectrum examples (dots) of the modulated connectivity *W*_mod_ = *WG* (*N*_*γ*_), where *G* is an optimized somatic modulation constrained to use one of the four modulation channels (up- or down-scaling of exc. or inh. neurons, see panel title). Contour lines (rand. som. mod.) enclose 99% of the eigenvalues of *W*_mod_ = *WG*_rand_ under random somatic modulations *G*_rand_ that use the same modulation channel as *G* (Methods). The strength of *G*_rand_ is the average strength of the optimized up-scaling of the same population, and is used for both its up- and down-scaling. **Bi-iv:** Example traces of neural dynamics ***x*** (*t*), modulated with *G* (teal) and unmodulated (blue). Inset shows magnified traces for *t* ∈ [0.5, 1.0] (sec). **Ci-iv:** Examples of readout adaptation (teal) from the initial reach (blue, dashed) to the target (orange), under optimized somatic modulation *G*. One readout dimension is shown; shading indicates the error. For all visualizations (except random modulation contours in panels Ai-iv), a single example (per channel) of somatic modulation was used, optimized on a reach adaptation task with *m* = 20 for a network with size *N* = 200, and shown for *γ* = *N*_*γ*_.

**Fig. S9.**
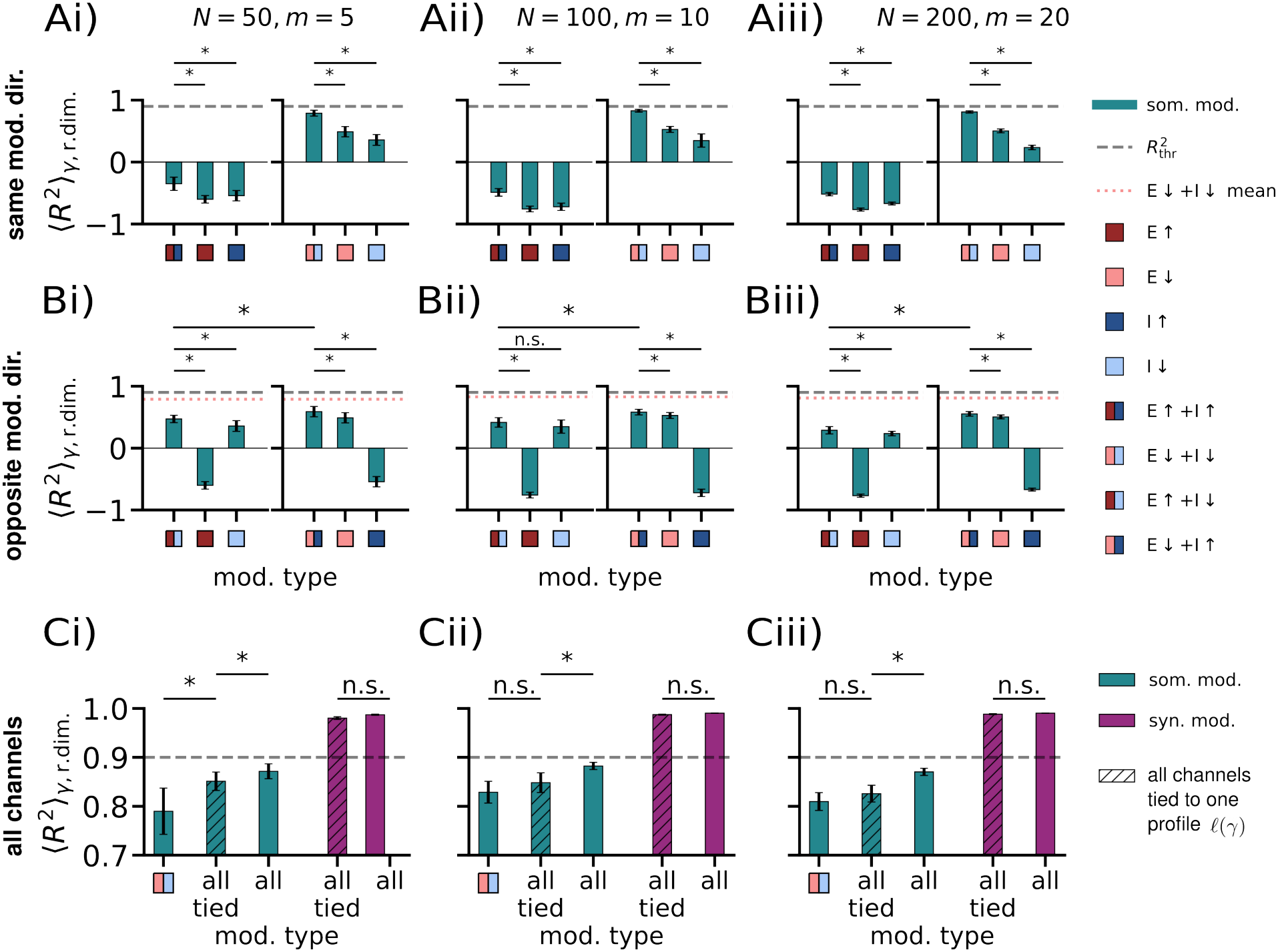
Somatic mode with different combinations of modulation channels. **A,i-iii:** Adaptation accuracy (avg. over *γ* and readout dim.) under somatic modulation with different pairs (two-colored squares) of excitatory (E) and inhibitory (I) modulation channels, that share the activity profile ℓ (*γ*) and modulation direction (up-scaling↑ or down-scaling ↓). Average accuracy of each pair is compared to the average accuracy achieved with a single channel (Methods). Bars indicate the mean and error bars one s.d. across networks; pairs of channels were tested for somatic mode only, since a single synaptic channel already sufficed to surpass the accuracy threshold (Fig. 6C). **B,i-iii:** Same as **A**, but for pairs of E and I channels with the opposite modulation direction. Pink dotted line: average adaptation accuracy achieved by a combination of two down-scaling channels for a given *N*. **C,i-iii:** Adaptation accuracy (avg. over *γ* and readout dim.) under somatic (teal) and synaptic (purple) modulation with four channels, sharing the same activity profile ℓ (*γ*) (”all tied”, hatched) vs. channels with independent activity profiles ℓ_*i*_ (*γ*) (”all”, as in Fig.6C). The pair of down-scaling channels (which achieved the best accuracy among all pairs) is shown for comparison with the “all tied” case of somatic modulation.

## References

1 J. Wang, D. Narain, E. A. Hosseini, and M. Jazayeri, “Flexible timing by temporal scaling of cortical responses,” Nature Neuroscience 21, 102–110 (2017).

2 E. D. Remington, D. Narain, E. A. Hosseini, and M. Jazayeri, “Flexible sensorimotor computations through rapid reconfiguration of cortical dynamics,” Neuron 98, 1005–1019.e5 (2018).

3 J. A. Gallego, M. G. Perich, S. N. Naufel, C. Ethier, S. A. Solla, and L. E. Miller, “Cortical population activity within a preserved neural manifold underlies multiple motor behaviors,” Nature Communications 9, 4233 (2018).

4 N. J. Marshall, J. I. Glaser, E. M. Trautmann, E. A. Amematsro, S. M. Perkins, M. N. Shadlen, L. F. Abbott, J. P. Cunningham, and M. M. Churchland, “Flexible neural control of motor units,” Nature Neuroscience 25, 1492–1504 (2022).

5 D. A. Sabatini and M. T. Kaufman, “Reach-dependent reorientation of rotational dynamics in motor cortex,” Nature Communications 15, 7007 (2024).

6 M. G. Perich, J. A. Gallego, and L. E. Miller, “A neural population mechanism for rapid learning,” Neuron 100, 964–976.e7 (2018).

7 X. Sun, D. J. O’Shea, M. D. Golub, E. M. Trautmann, S. Vyas, S. I. Ryu, and K. V. Shenoy, “Cortical preparatory activity indexes learned motor memories,” Nature 602, 274–279 (2022).

8 M. Schimel, T.-C. Kao, and G. Hennequin, “When and why does motor preparation arise in recurrent neural network models of motor control?” eLife 12, RP89131 (2024).

9 M. M. Churchland and K. V. Shenoy, “Preparatory activity and the expansive null-space,” Nature Reviews Neuroscience 25, 213–236 (2024).

10 V. Mante, D. Sussillo, K. V. Shenoy, and W. T. Newsome, “Context-dependent computation by recurrent dynamics in prefrontal cortex,” Nature 503, 78–84 (2013).

11 D. Sussillo, M. M. Churchland, M. T. Kaufman, and K. V. Shenoy, “A neural network that finds a naturalistic solution for the production of muscle activity,” Nature Neuroscience 18, 1025–1033 (2015).

12 N. F. Hardy, V. Goudar, J. L. Romero-Sosa, and D. V. Buonomano, “A model of temporal scaling correctly predicts that motor timing improves with speed,” Nature Communications 9, 4732 (2018).

13 L. Logiaco, L. Abbott, and S. Escola, “Thalamic control of cortical dynamics in a model of flexible motor sequencing,” Cell Reports 35, 109090 (2021).

14 M. Beiran, N. Meirhaeghe, H. Sohn, M. Jazayeri, and S. Ostojic, “Parametric control of flexible timing through low-dimensional neural manifolds,” Neuron 111, 739–753.e8 (2023).

15 N. Islah, G. Etter, M. Tugsbayar, B. T. Gurbuz, B. Richards, and E. B. Muller, “Learning to combine top-down context and feed-forward representations under ambiguity with apical and basal dendrites,” Cerebral Cortex 35, bhaf134 (2025).

16 D. Sussillo and L. Abbott, “Generating coherent patterns of activity from chaotic neural networks,” Neuron 63, 544–557 (2009).

17 L. B. Naumann, J. Keijser, and H. Sprekeler, “Invariant neural subspaces maintained by feedback modulation,” eLife 11, e76096 (2022).

18 M. Tugsbayar, M. Li, E. B. Muller, and B. Richards, “Top-down feedback matters: Functional impact of brainlike connectivity motifs on audiovisual integration,” bioRxiv (2025), 10.1101/2024.10.01.615270.

19 L. Agueci and N. A. Cayco-Gajic, “Distributed learning across fast and slow neural systems supports efficient motor adaptation,” bioRxiv (2025), 10.1101/2025.06.01.657238.

20 R. Pang, J. Arbelaiz, and J. W. Pillow, “Learning neural dynamics through instructive signals,” bioRxiv (2025), 10.1101/2025.08.30.673300.

21 B. Feulner, M. G. Perich, L. E. Miller, C. Clopath, and J. A. Gallego, “A neural implementation model of feedback-based motor learning,” Nature Communications 16, 1805 (2025).

22 J.-M. Fellous and C. Linster, “Computational models of neuromodulation,” Neural Computation 10, 771–805 (1998).

23 E. Marder and V. Thirumalai, “Cellular, synaptic and network effects of neuromodulation,” Neural Networks 15, 479–493 (2002).

24 E. Marder, “Neuromodulation of neuronal circuits: Back to the future,” Neuron 76, 1–11 (2012).

25 G. B. Miles and K. T. Sillar, “Neuromodulation of vertebrate locomotor control networks,” Physiology 26, 393–411 (2011).

26 J. M. Shine, E. J. Müller, B. Munn, J. Cabral, R. J. Moran, and M. Breakspear, “Computational models link cellular mechanisms of neuromodulation to large-scale neural dynamics,” Nature Neuroscience 24, 765–776 (2021).

27 J. Mei, E. Muller, and S. Ramaswamy, “Informing deep neural networks by multiscale principles of neuromodulatory systems,” Trends in Neurosciences 45, 237–250 (2022).

28 E. C. Witts, M. A. Mathews, and A. J. Murray, “The locus coeruleus directs sensory-motor reflex amplitude across environmental contexts,” Current Biology 33, 4679–4688.e3 (2023).

29 E. Salinas and P. Thier, “Gain modulation,” Neuron 27, 15–21 (2000).

30 A. A. Disney, K. V. Domakonda, and C. Aoki, “Differential expression of muscarinic acetylcholine receptors across excitatory and inhibitory cells in visual cortical areas v1 and v2 of the macaque monkey,” Journal of Comparative Neurology 499, 49–63 (2006).

31 K. Thurley, W. Senn, and H.-R. Lüscher, “Dopamine increases the gain of the input-output response of rat prefrontal pyramidal neurons,” Journal of Neurophysiology 99, 2985–2997 (2008).

32 K. Wei, J. I. Glaser, L. Deng, C. K. Thompson, I. H. Stevenson, Q. Wang, T. G. Hornby, C. J. Heckman, and K. P. Kording, “Serotonin affects movement gain control in the spinal cord,” Journal of Neuroscience 34, 12690–12700 (2014).

33 K. A. Ferguson and J. A. Cardin, “Mechanisms underlying gain modulation in the cortex,” Nature Reviews Neuroscience 21, 80–92 (2020).

34 G. Wainstein, C. J. Whyte, K. A. Ehgoetz Martens, E. J. Müller, V. Medel, B. Anderson, E. Stöttinger, J. Danckert, B. R. Munn, and J. M. Shine, “Evidence from pupillometry, fmri, and rnn modelling shows that gain neuromodulation mediates task-relevant perceptual switches,” eLife 13, RP93191 (2025).

35 P. S. Katz, P. A. Getting, and W. N. Frost, “Dynamic neuromodulation of synaptic strength intrinsic to a central pattern generator circuit,” Nature 367, 729–731 (1994).

36 M. E. Hasselmo, “The role of acetylcholine in learning and memory,” Current Opinion in Neurobiology 16, 710–715 (2006).

37 J. A. Ribeiro and A. M. Sebastião, “Modulation and metamodulation of synapses by adenosine,” Acta Physiologica 199, 161–169 (2010).

38 B. R. Johnson, J. M. Brown, M. D. Kvarta, J. Y. J. Lu, L. R. Schneider, F. Nadim, and R. M. Harris-Warrick, “Differential modulation of synaptic strength and timing regulate synaptic efficacy in a motor network,” Journal of Neurophysiology 105, 293–304 (2011).

39 C. I. Bargmann, “Beyond the connectome: How neuromodulators shape neural circuits,” BioEssays 34, 458–465 (2012).

40 F. Nadim and D. Bucher, “Neuromodulation of neurons and synapses,” Current Opinion in Neurobiology 29, 48–56 (2014).

41 C. D. Swinehart and L. F. Abbott, “Supervised learning through neuronal response modulation,” Neural Computation 17, 609–631 (2005).

42 N. Vecoven, D. Ernst, A. Wehenkel, and G. Drion, “Introducing neuromodulation in deep neural networks to learn adaptive behaviours,” PLOS ONE 15, e0227922 (2020).

43 C. Haimerl, D. A. Ruff, M. R. Cohen, C. Savin, and E. P. Simoncelli, “Targeted v1 comodulation supports task-adaptive sensory decisions,” Nature Communications 14, 7879 (2023).

44 N. T. Cónsul, S. Avrillon, M. Bräcklein, J. A. Gallego, and D. Farina, “Neuromodulation enables transient flexible control of motoneurons,” bioRxiv (2026), 10.64898/2026.05.01.721852.

45 A. Dubreuil, A. Valente, M. Beiran, F. Mastrogiuseppe, and S. Ostojic, “The role of population structure in computations through neural dynamics,” Nature Neuroscience 25, 783–794 (2022).

46 G. Vedovati and S. Ching, “Synergistic pathways of modulation enable robust task packing within neural dynamics,” Neural Computation 37, 1529–1550 (2025).

47 B. Feulner, M. G. Perich, R. H. Chowdhury, L. E. Miller, J. A. Gallego, and C. Clopath, “Small, correlated changes in synaptic connectivity may facilitate rapid motor learning,” Nature Communications 13, 5163 (2022).

48 K. Aitken and S. Mihalas, “Neural population dynamics of computing with synaptic modulations,” eLife 12, e83035 (2023).

49 K. Aitken, L. Campagnola, M. E. Garrett, S. R. Olsen, and S. Mihalas, “Simple synaptic modulations implement diverse novelty computations,” Cell Reports 43, 114188 (2024).

50 J. Costacurta, S. Bhandarkar, D. Zoltowski, and S. Linderman, “Structured flexibility in recurrent neural networks via neuromodulation,” in Advances in Neural Information Processing Systems 37, NeurIPS 2024 (Neural Information Processing Systems Foundation, Inc. (NeurIPS), 2024) p. 1954–1972.

51 H. O. Wernecke, A. B. Lehr, and A. Kumar, “Controlling spatio-temporal sequences of neural activity by local synaptic changes,” The Journal of Neuroscience 46, e1506252026 (2026).

52 X. Zhang, M. Altrabulsi, W. Xu, R. Wimmer, M. M. Halassa, and Z. S. Chen, “Multiplicative couplings facilitate rapid learning and information gating in recurrent neural networks,” bioRxiv (2025), 10.1101/2025.07.11.663676.

53 O. Marschall, D. G. Clark, and A. Litwin-Kumar, “A theory of multi-task computation and task selection,” bioRxiv (2026), 10.64898/2025.12.12.693832.

54 A. Benjamin, K. Daruwalla, C. Pehle, and A. Zador, “Walking the weight manifold: a topological approach to conditioning inspired by neuromodulation,” arXiv (2025), 10.48550/arXiv.2505.22994.

55 B. Tsuda, S. C. Pate, K. M. Tye, H. T. Siegelmann, and T. J. Sejnowski, “Neuromodulators generate multiple context-relevant behaviors in recurrent neural networks,” Neural Computation 38, 292–327 (2026).

56 J. P. Stroud, M. A. Porter, G. Hennequin, and T. P. Vogels, “Motor primitives in space and time via targeted gain modulation in cortical networks,” Nature Neuroscience 21, 1774–1783 (2018).

57 G. Hennequin, T. P. Vogels, and W. Gerstner, “Optimal control of transient dynamics in balanced networks supports generation of complex movements,” Neuron 82, 1394–1406 (2014).

58 P. Strata and R. Harvey, “Dale’s principle,” Brain Research Bulletin 50, 349–350 (1999).

59 M. M. Churchland, J. P. Cunningham, M. T. Kaufman, J. D. Foster, P. Nuyujukian, S. I. Ryu, and K. V. Shenoy, “Neural population dynamics during reaching,” Nature 487, 51–56 (2012).

60 W. F. Podlaski, E. J. Agnes, and T. P. Vogels, “High capacity and dynamic accessibility in associative memory networks with context-dependent neuronal and synaptic gating,” Phys. Rev. X 15, 011057 (2025).

61 X. Li, D. Bucher, and F. Nadim, “Distinct co-modulation rules of synapses and voltage-gated currents coordinate interactions of multiple neuromodulators,” The Journal of Neuroscience 38, 8549–8562 (2018).

62 A. C. Schneider, E. Cronin, N. Daur, D. Bucher, and F. Nadim, “Convergent comodulation reduces interindividual variability of circuit output,” eNeuro 11 (2024), 10.1523/ENEURO.0167-24.2024.

63 J. Schiemann, P. Puggioni, J. Dacre, M. Pelko, A. Domanski, M. C. van Rossum, and I. Duguid, “Cellular mechanisms underlying behavioral state-dependent bidirectional modulation of motor cortex output,” Cell Reports 11, 1319–1330 (2015).

64 N. Santana and F. Artigas, “Laminar and cellular distribution of monoamine receptors in rat medial prefrontal cortex,” Frontiers in Neuroanatomy 11 (2017), 10.3389/fnana.2017.00087.

65 G. Radnikow and D. Feldmeyer, “Layer- and cell type-specific modulation of excitatory neuronal activity in the neocortex,” Frontiers in Neuroanatomy 12 (2018), 10.3389/fnana.2018.00001.

66 J. Cousineau, L. Lescouzères, A. Taupignon, L. Delgado-Zabalza, E. Valjent, J. Baufreton, and M. Le Bon-Jégo, “Dopamine d2-like receptors modulate intrinsic properties and synaptic transmission of parvalbumin interneurons in the mouse primary motor cortex,” eNeuro 7 (2020), 10.1523/ENEURO.0081-20.2020.

67 M. Rampon, J. Carponcy, M. Missaire, R. Bouet, R. Parmentier, J.-C. Comte, G. Malleret, and P. A. Salin, “Synapse-specific modulation of synaptic responses by brain states in hippocampal pathways,” The Journal of Neuroscience 43, 1191–1210 (2023).

68 D. Bakshinska, W. Y. Liu, R. Schultz, R. S. Stowers, A. Hoagland, C. Cypranowska, C. Stanley, S. H. Younger, Z. L. Newman, and E. Y. Isacoff, “Synapse-specific catecholaminergic modulation of neuronal glutamate release,” Proceedings of the National Academy of Sciences 122, e2420496121 (2025).

69 A. G. Yee, Y. Liao, B. S. Muntean, and C. P. Ford, “Discrete spatiotemporal encoding of striatal dopamine transmission,” Science 389, 200–206 (2025).

70 G. Strang, Introduction to Linear Algebra, 5th ed. (Wellesley-Cambridge Press, Wellesley, MA, 2016).

71 T. Strydom, G. V. Dalla Riva, and T. Poisot, “Svd entropy reveals the high complexity of ecological networks,” Frontiers in Ecology and Evolution 9 (2021), 10.3389/fevo.2021.623141.

72 Harris-Warrick, “Checks and balances in neuromodulation,” Frontiers in Behavioral Neuroscience 4 (2010), 10.3389/fnbeh.2010.00047.

73 M. Amargos-Bosch, “Co-expression and in vivo interaction of serotonin1a and serotonin2a receptors in pyramidal neurons of prefrontal cortex,” Cerebral Cortex 14, 281–299 (2004).

74 T. Kawashima, M. F. Zwart, C.-T. Yang, B. D. Mensh, and M. B. Ahrens, “The serotonergic system tracks the outcomes of actions to mediate shortterm motor learning,” Cell 167, 933–946.e20 (2016).

75 J. A. da Silva, F. Tecuapetla, V. Paixão, and R. M. Costa, “Dopamine neuron activity before action initiation gates and invigorates future movements,” Nature 554, 244–248 (2018).

76 R. N. Hughes, K. I. Bakhurin, E. A. Petter, G. D. Watson, N. Kim, A. D. Friedman, and H. H. Yin, “Ventral tegmental dopamine neurons control the impulse vector during motivated behavior,” Current Biology 30, 2681–2694.e5 (2020).

77 P. Bornert and S. Bouret, “Locus coeruleus neurons encode the subjective difficulty of triggering and executing actions,” PLOS Biology 19, e3001487 (2021).

78 M. D. Mendonça, J. A. da Silva, L. F. Hernandez, I. Castela, J. Obeso, and R. M. Costa, “Dopamine neuron activity encodes the length of upcoming contralateral movement sequences,” Current Biology 34, 1034–1047.e4 (2024).

79 T. Kawashima, Z. Wei, R. Haruvi, I. Shainer, S. Narayan, H. Baier, and M. B. Ahrens, “Voltage imaging reveals circuit computations in the raphe underlying serotonin-mediated motor vigor learning,” Neuron 113, 2692–2707.e8 (2025).

80 M. Gorkowska-Nosal, G. Drwiega, L. Szumiec, J. Rodriguez Parkitna, and P. E. Cieslak, “The role of dopamine-sensitive motor cortical circuits in the development and execution of skilled forelimb movements,” iScience 29, 114983 (2026).

81 G. Christodoulou, T. P. Vogels, and E. J. Agnes, “Regimes and mechanisms of transient amplification in abstract and biological neural networks,” PLOS Computational Biology 18, 1–32 (2022).

82 A. A. Russo, S. R. Bittner, S. M. Perkins, J. S. Seely, B. M. London, A. H. Lara, A. Miri, N. J. Marshall, A. Kohn, T. M. Jessell, L. F. Abbott, J. P. Cunningham, and M. M. Churchland, “Motor cortex embeds muscle-like commands in an untangled population response,” Neuron 97, 953–966.e8 (2018).

83 A. K. Suresh, J. M. Goodman, E. V. Okorokova, M. Kaufman, N. G. Hatsopoulos, and S. J. Bensmaia, “Neural population dynamics in motor cortex are different for reach and grasp,” eLife 9, e58848 (2020).

84 A. Klaus, J. A. da Silva, and R. M. Costa, “What, if, and when to move: Basal ganglia circuits and self-paced action initiation,” Annual Review of Neuroscience 42, 459–483 (2019).

85 A. Zolin, R. Cohn, R. Pang, A. F. Siliciano, A. L. Fairhall, and V. Ruta, “Context-dependent representations of movement in drosophila dopaminergic reinforcement pathways,” Nature Neuroscience 24, 1555–1566 (2021).

86 G. Christodoulou and T. P. Vogels, “The eigenvalue value (in neuro-science),” OSF Preprints (2022), 10.31219/osf.io/evqhy.

87 M. Sarter, V. Parikh, and W. M. Howe, “Phasic acetylcholine release and the volume transmission hypothesis: time to move on,” Nature Reviews Neuroscience 10, 383–390 (2009).

88 K. Fuxe, A. B. Dahlström, G. Jonsson, D. Marcellino, M. Guescini, M. Dam, P. Manger, and L. Agnati, “The discovery of central monoamine neurons gave volume transmission to the wired brain,” Progress in Neuro-biology 90, 82–100 (2010).

89 A. A. Disney and M. J. Higley, “Diverse spatiotemporal scales of cholinergic signaling in the neocortex,” The Journal of Neuroscience 40, 720–725 (2020).

90 A. Cruikshank, H. F. Nijhout, J. Best, and M. Reed, “Dynamical questions in volume transmission,” Journal of Biological Dynamics 17, 2269986 (2023).

91 O. D. özçete, A. Banerjee, and P. S. Kaeser, “Mechanisms of neuromodulatory volume transmission,” Molecular Psychiatry 29, 3680–3693 (2024).

92 A. A. Disney, C. Aoki, and M. J. Hawken, “Gain modulation by nicotine in macaque v1,” Neuron 56, 701–713 (2007).

93 H. Markram, M. Toledo-Rodriguez, Y. Wang, A. Gupta, G. Silberberg, and C. Wu, “Interneurons of the neocortical inhibitory system,” Nature Reviews Neuroscience 5, 793–807 (2004).

94 K. Wiencke, A. Horstmann, D. Mathar, A. Villringer, and J. Neumann, “Dopamine release, diffusion and uptake: A computational model for synaptic and volume transmission,” PLOS Computational Biology 16, 1–26 (2020).

95 A. R. O. Martins and R. C. Froemke, “Coordinated forms of noradrenergic plasticity in the locus coeruleus and primary auditory cortex,” Nature Neuroscience 18, 1483–1492 (2015).

96 S. Zhou and D. V. Buonomano, “Unified control of temporal and spatial scales of sensorimotor behavior through neuromodulation of short-term synaptic plasticity,” Science Advances 10, eadk7257 (2024).

97 J. Mei, A. Rodriguez-Garcia, D. Takeuchi, G. Wainstein, N. Hubig, Y. Mohsenzadeh, and S. Ramaswamy, “Improving the adaptive and continuous learning capabilities of artificial neural networks: Lessons from multineuromodulatory dynamics,” arXiv (2025), 10.48550/arXiv.2501.06762.

98 R. T. Q. Chen, “torchdiffeq,” (2018).

99 G. Hennequin, T. P. Vogels, and W. Gerstner, “Non-normal amplification in random balanced neuronal networks,” Phys. Rev. E 86, 011909 (2012).

100 A. Paszke, S. Gross, F. Massa, A. Lerer, J. Bradbury, G. Chanan, T. Killeen, Z. Lin, N. Gimelshein, L. Antiga, A. Desmaison, A. Kopf, E. Yang, Z. De-Vito, M. Raison, A. Tejani, S. Chilamkurthy, B. Steiner, L. Fang, J. Bai, and S. Chintala, “Pytorch: An imperative style, high-performance deep learning library,” in Advances in Neural Information Processing Systems, Vol. 32, edited by H. Wallach, H. Larochelle, A. Beygelzimer, F. d’Alché-Buc, E. Fox, and R. Garnett (Curran Associates, Inc., 2019).

101 D. P. Kingma and J. Ba, “Adam: A method for stochastic optimization,” (2017).

